# A commercial biostimulant depleted root defence metabolites in seedlings, with tree species-dependent microbiome responses

**DOI:** 10.64898/2026.12.16.774446

**Authors:** Romain Darriaut, Pauline Lenfant, Noémy Pietruszka, Arnaud De Grave, Marion Chorin, Thomas Delhaye, Céline Roose-Amsaleg, Cécile Monard

## Abstract

Commercial biostimulants that combine a prebiotic with plant growth-promoting rhizobacteria (PGPR) are sold to help tree seedlings establish, but their effects across tree species and substrates are poorly known. We applied such a biostimulant, a prebiotic combined with two PGPR strains (*Azotobacter chroococcum* and *Paenibacillus mucilaginosus*), to two-year-old bare-root seedlings of Douglas fir, sessile oak and common hornbeam grown for four months in a greenhouse in a nutrient-poor field soil and, for hornbeam, also in a potting soil. We monitored rhizosphere and root bacterial communities by 16S rRNA gene metabarcoding of DNA and cDNA, the root metabolome by untargeted liquid chromatography-tandem mass spectrometry (LC-MS/MS), and seedling growth.

Both strains were detected and active in the rhizosphere of all three species. The biostimulant did not improve growth and reduced fresh biomass by 14 to 26 %. In hornbeam, the loss occurred in both field soil and potting soil. Tree species explained up to 26 % of bacterial community variance, against at most 11 % for treatment. Rhizosphere-root coupling was tight in Douglas fir regardless of treatment, disrupted by the biostimulant in hornbeam, and absent in oak. The root metabolome was mostly depleted, especially in shikimate and phenylpropanoid defence compounds. Multi-omic integration confirmed tree species as a stronger driver than the biostimulant.

Overall, the treatment established in the rhizosphere but did not provide a growth benefit and was associated with reduced seedling biomass. These results highlight the importance of considering tree species and substrate when evaluating generalist commercial biostimulants for reforestation.

**Highlights:**

- Both PGPR strains established and stayed active in the rhizosphere of all three trees
- The biostimulant cut seedling fresh biomass by 14 to 26 % within four months
- Root metabolomes were mostly depleted, notably in phenylpropanoid defence compounds
- Treated oak was shorter and lighter, with the strongest root metabolome response
- Treatment broke rhizosphere-root bacterial coupling in hornbeam, not in Douglas fir

## Introduction

In European reforestation and afforestation projects, first-year seedling mortality can exceed 20% under stressful site conditions (Mataruga *et al*., 2023). On degraded or nutrient-poor post-agricultural soils, losses reach 40 to 60 % over several years, most of them during the first growing season (Bianchi *et al*., 2019). Abiotic stress is not the only cause, as transplanted bare-root seedlings lose their nursery microbiome and must assemble a new rhizosphere community from a recipient soil that may lack suitable taxa (Busby *et al*., 2022).

The rhizosphere microbiome supports nitrogen fixation, phosphate solubilisation, phytohormone production and pathogen suppression (Park *et al*., 2023). However, in recently transplanted seedlings, a small root system and immature exudation limit this support (Galindo-Castañeda *et al*., 2024), just when it would be most useful. Inoculation with plant growth-promoting rhizobacteria (PGPR) has been proposed to fill this gap. Yet greenhouse results often fail in the field, where harsher and more variable conditions limit the persistence of introduced strains in resident communities orders of magnitude larger than the inoculum (Kaminsky *et al*., 2019; Busby *et al*., 2022).

Commercial biostimulants often combine PGPR with a prebiotic, an organic substrate meant to feed them, as a strategy to palliate stress during plant transplantation (Darriaut *et al*., 2025). Two PGPR species with complementary functions are common in such formulations: *Azotobacter chroococcum*, a free-living diazotroph producing phytohormones (Aasfar *et al*., 2021), and Paenibacillus mucilaginosus, which solubilises phosphorus and potassium (Wang *et al*., 2023). However, in a one-year field trial on Douglas fir, soil inoculation with these two bacteria combined with a prebiotic was associated with soil acidification, ammonium accumulation, altered nitrogen cycling, a decline in symbiotrophic fungi and a relative increase in putative plant pathogens (Darriaut *et al*., 2026). These effects on soil functioning came with branch dieback of seedlings, depending on past land use. Whether such effects occur in other tree species, and through which microbial and plant processes, remains unknown.

The potential of multi-omics approaches to investigate such interactions has been demonstrated in vegetable farming and crop systems. Untargeted LC-MS metabolomics has shown reproducible PGPR-induced shifts in plant secondary metabolism, including phenylpropanoids, flavonoids and phytohormones (Mhlongo *et al*., 2020; Mashabela *et al*., 2022). Sequencing both DNA and cDNA separates the total community from its potentially active members, and can therefore track whether inoculated strains persist and remain active, whereas most studies judge inoculation by plant performance alone (Finkel *et al*., 2017; Kaminsky *et al*., 2019). Applied to the same samples, the two approaches have linked rhizosphere microbiome restructuring to changes in the root metabolome in crops (Zhang *et al*., 2025), but, to our knowledge, they have not been used on tree seedlings treated with a biostimulant. The growth substrate also matters, since soil physicochemical properties act as strong filters on microbial communities and inoculant establishment (van der Heijden and Hartmann, 2016; Fierer, 2017). How substrate quality changes the response to a biostimulant has not been tested across several tree species.

Here, we grew two-year-old bare-root seedlings of Douglas fir (*Pseudotsuga menziesii*), sessile oak (*Quercus petraea*) and common hornbeam (*Carpinus betulus*) for four months in a greenhouse. These species are relevant to reforestation in north-western Europe. Sessile oak and Douglas fir were among the most planted species in the recent French forest renewal programme (Ministère de l’Agriculture et de la Souveraineté alimentaire, 2024), France holds about half of the Douglas fir plantations in Europe (Da Ronch *et al*., 2016), and hornbeam is a widespread native broadleaf of temperate European forests (Sikkema *et al*., 2016). Plants grew in a nutrient-poor field soil or, for hornbeam, also in potting soil. Half the plants received the biostimulant at transplanting and again two months later. We followed rhizosphere and root bacterial communities by 16S rRNA gene metabarcoding of DNA and cDNA, the root metabolome by untargeted LC-MS/MS, and seedling growth.

We hypothesized that (i) the two bacterial strains would establish in the rhizosphere and remain metabolically active; (ii) the biostimulant would not improve seedling growth, as suggested by the previous field trial (Darriaut *et al*., 2026), but would induce changes in root metabolism, particularly in defence-related pathways such as phenylpropanoid and flavonoid biosynthesis (Mhlongo *et al*., 2020; Mashabela *et al*., 2022). We further expected these responses to vary among tree species and substrates; and (iii) changes in bacterial community composition and activity would be associated with shifts in the root metabolome, as previously reported in crop systems (Zhang *et al*., 2025).

## Material and methods

### Experimental design and plant material

The greenhouse experiment ran from November 2023 to February 2024, using two-year-old bare-root seedlings of three tree species obtained from Bauchery nursery (Crouy-sur-Cosson, France): Douglas fir (*Pseudotsuga menziesii* Mirb. Franco), sessile oak (*Quercus petraea* Matt. Liebl.), and common hornbeam (*Carpinus betulus* L.) (**Figure 1.A**). For each species, 60 plants were used, 30 were assigned to the combined prebiotic plus probiotic treatment, and 30 remained untreated. An additional cohort of 60 hornbeam seedlings (30 treated, 30 untreated) was grown in a commercial peat-based substrate (hereafter potting soil), to test the effect of substrate. Plants were grown in 7-L pots filled with the prepared substrate up to the standard repotting line. The greenhouse temperature was set at 20 °C during the day and 15 °C at night under natural photoperiod. Each pot received approximately 500 mL of distilled water per week. Plants were randomly distributed across greenhouse benches to avoid spatial bias.

**Figure 1:**
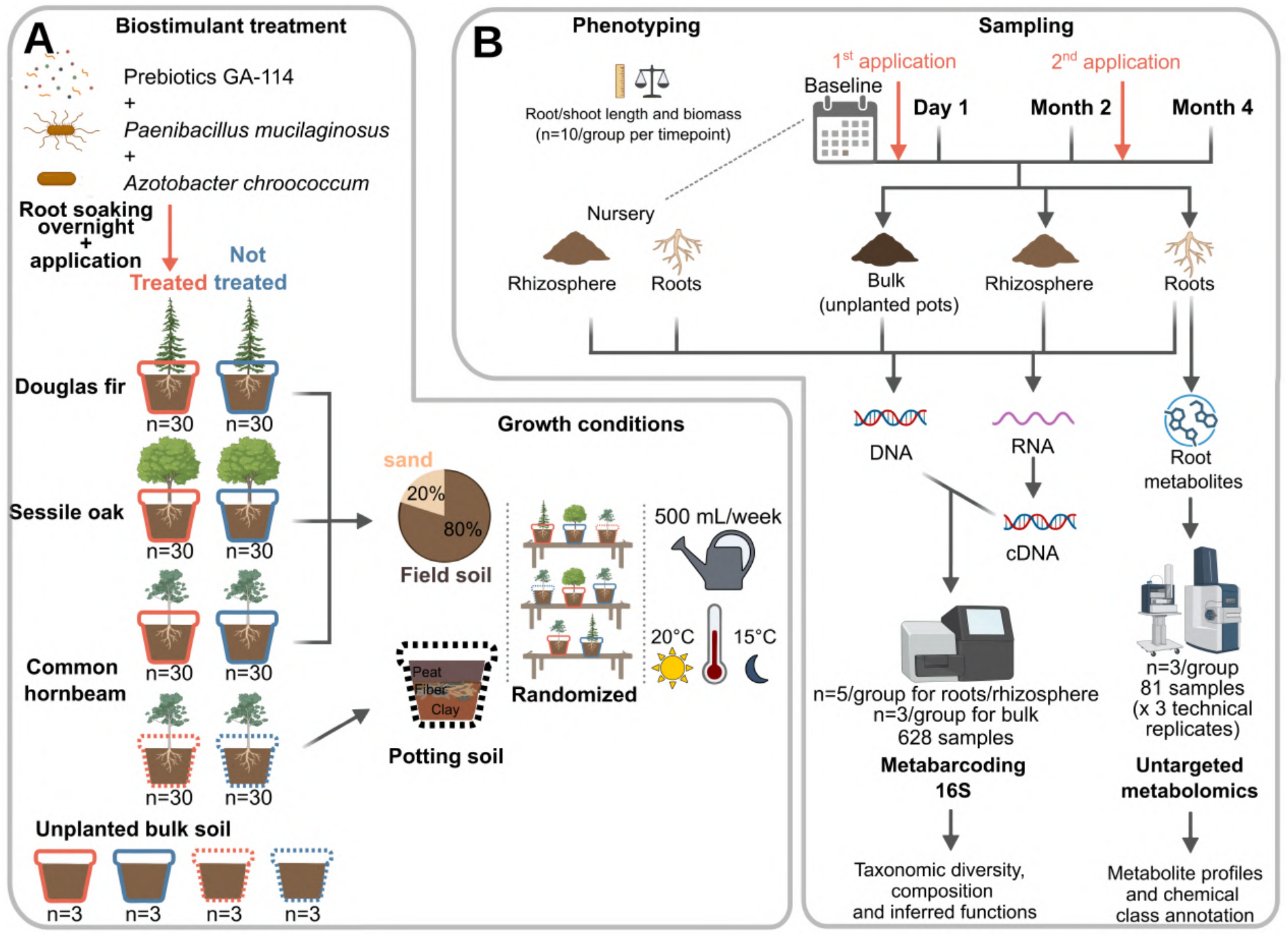
Experimental design (A) and sampling timeline, with the analyses performed at each time point (B).

### Soil substrate preparation

Field soil was collected from the top 0-30 cm layer of a stockpile of backfill soil with no cultivation history, at an experimental dairy farm of UMR PEGASE, INRAE (Méjusseaume, France). Soil physico-chemical characterization was performed on three replicate soil cores (10 × 25 cm) taken 1 m apart (Auréa Agrosciences, La Membrolle, France). The soil was classified as sandy clay loam with low organic matter content (1.2 %), a C/N ratio of 8.3, and a cation exchange capacity (CEC) of 6.5 cmol⁺.kg^-1^ (**Supplementary Table S1**). This nutrient-poor substrate was chosen deliberately to maximise the detectability of treatment effects.

Tree growing substrate was prepared from approximately 2 tons of field soil cleared of rocks, roots and plant debris, sieved to < 2 cm, and mixed with sterilized sand (4:1, v/v). The potting soil consisted of a commercial peat-based growing substrate (BP2 GreenFibre Argile, code 716, Klasmann-Deilmann, Geeste, Germany) made of frozen black peat, blonde peat (0-20 mm fraction), wood fibre obtained by thermal and mechanical defibration of sustainably managed softwood, and clay, supplemented with NPK mineral fertilizer (pH 6.0, 1 kg.m^-3^ PGMix 14-10-18).

### Biostimulant treatments

The treatments were the same as those used by Darriaut *et al*. (2026). The chemical prebiotic GA-114 and the two probiotics were provided by the manufacturer. GA-114 is a liquid prebiotic containing organic acids (pH = 6.2, acetic acid 0.4 %, citric acid 1.1 %, and lignosulfonic acid), polysaccharides, polyketides derived from bacterial fermentation, and trace elements including manganese sulfate (1 %), zinc sulfate (0.5 %), copper sulfate (0.1 %), cobalt sulfate (0.1 %), nickel sulfate (0.1 %), and boron. The two probiotics contained nitrogen-fixing *Azotobacter chroococcum* (5×10^9^ CFUs.mL^-1^) and phosphate-solubilizing *Paenibacillus mucilaginosus* (5×10^7^ CFUs.mL^-1^), respectively. Product concentrations followed the manufacturer’s recommendations. The two strains were mixed together in equal volumes and diluted to a working concentration of 10^8^ CFUs.mL^-1^ prior to application, but were never mixed with the prebiotic.

Treated plants received three applications. (1) Before transplanting, roots were soaked overnight in the mixed probiotic solution only (150 mL of probiotics diluted to 10^8^ CFUs.mL^-1^ in 2850 mL of ultrapure water, in tree species-specific containers), to bring the inoculants into contact with the roots. (2) The day after transplantation, each treated plant received 50 ± 0.5 mL of a 1:10 (v/v) dilution of the prebiotic solution at the collar, immediately followed by 50 ± 0.5 mL of the mixed probiotic solution. (3) The same soil application was repeated 2 months later. Untreated plants were soaked overnight in ultrapure water and received the same volume of ultrapure water at each application.

### Sampling and phenotyping

Samples were collected at four time points: (i) at the nursery prior to transplantation and root soaking (Nursery), (ii) 24 h after the first ‘on-soil’ treatment application (Day 1), (iii) two months after the initial treatment, prior to the second ‘on-soil’ treatment application (Month 2), and (iv) four months after the initial treatment (Month 4) (**Figure 1.B)**. Three unplanted pots per substrate and treatment were also sampled at each time point, and three per substrate at Day 0, before treatment. Their contents are hereafter called bulk soil and bulk potting soil. For each tree species × treatment combination (and substrate for hornbeam), ten of the 30 plants were harvested at each of day 1, month 2 and month 4 for phenotyping. Five of these ten were sampled for metabarcoding (DNA and cDNA), and three of the five for untargeted metabolomics. Nursery plants (n = 10 per species) were sampled in the same way before transplantation.

At each sampling event, seedlings were unpotted and approximately 5 g of rhizosphere soil was collected from randomly selected root sections by gentle shaking. Soil samples were immediately snap-frozen in liquid nitrogen and stored at -80 °C for DNA and RNA co-extraction. Roots were then washed three times in distilled water and once in 70 % (v/v) ethanol. They were blotted dry on sterile paper, snap-frozen in liquid nitrogen, ground to a fine powder under liquid nitrogen using a mortar and pestle, and stored at -80 °C for DNA, RNA and metabolite extractions. Because roots were washed but not surface-sterilised, root samples include rhizoplane and endosphere bacteria, hereafter root communities. Whole-tree fresh biomass (roots and shoots combined, after soil removal), trunk diameter, root length and shoot length were measured on the ten plants per group the day after sampling for phenotyping.

### Nucleic acids co-extraction

Total DNA and RNA were co-extracted from 125 mg of rhizosphere or bulk soil, or 50 mg of root powder using Lysing Matrix E tubes (MP Biomedicals, Germany). Samples were lysed in 650 µL of CTAB buffer (5 % CTAB, 0.7 M NaCl, 240 mM K-phosphate pH 5.8, 2 % β-mercaptoethanol) at 65 °C, followed by addition of 650 µL phenol-chloroform-isoamyl alcohol (25:24:1, pH 4.5) and bead-beating (2 × 1 min, 3 s vortex). After centrifugation (11 000 × g, 10 min, 4 °C), the aqueous phase was extracted with chloroform-isoamyl alcohol (24:1) and nucleic acids were precipitated with 30 % PEG 8000-0.7 M NaCl and glycogen (0.066 mg mL⁻¹) for 2 h at 4 °C. The pellet was washed in 70 % ethanol and resuspended in 30 µL RNase-free water. Fifteen microlitres were stored at -20 °C for DNA analysis. For RNA, 1 µL of RNase inhibitor (40 U µL⁻¹, Roche) was added prior to reverse transcription using the TransScript® One-Step gDNA Removal and cDNA Synthesis SuperMix kit. In a subset of samples, a diagnostic 16S rRNA gene PCR was performed after DNase treatment to confirm complete gDNA removal.

### Metabolite extraction

Frozen root powder was thawed on ice and bead-beaten (1 min, 25 s^-1^, Retsch MM301) in 800 µL ice-cold methanol:chloroform:water (2.5:1:0.5, v/v/v) with five tungsten beads. Extracts were centrifuged (20 000 × g, 5 min, 4 °C), 240 µL of the supernatant was collected, dried under vacuum, resuspended in the injection solvent and spiked with isoproturon and L-carnitine-d9 as internal standards (2.5 µM, Sigma-Aldrich). The spiked extracts were stored at -20 °C until LC-MS analysis.

### Untargeted LC-MS/MS acquisition

Samples were analysed by untargeted liquid chromatography-tandem mass spectrometry (LC-MS/MS) in positive electrospray ionization mode (ESI+) on a timsTOF instrument (Bruker Daltonics) coupled to a Vanquish UHPLC Systems (Thermo Fisher Scientific). Chromatographic separation was performed on a Waters Acquity UPLC CSH C18 column (2.1 × 100 mm, 1.7 µm) maintained at 40 °C. Mobile phase A consisted of water + 0.1 % formic acid, and mobile phase B of acetonitrile + 0.1 % formic acid. The flow rate was 0.4 mL min⁻¹. The gradient elution was as follows: 0-1 min kept constant at 1% B, 1-4 min increased to 10% B, 4-9.5 min increased to 100% B, 9.5-13 min kept constant at 100% B, 13-13.01 decreased to 1% B and 13.01-17 min kept constant at 1% B for column re-equilibration. The ionization settings were as follows: capillary voltage 4500 V, nebulizer 2.2 bar, dry gas 10 L min⁻¹, dry temperature 220 °C. MS data were acquired over a mass range of m/z 20-1300 with PASEF data-dependent MS/MS acquisition. Three separate analytical batches were run (one per tree species), with quality control (QC) pooled samples injected every 8 samples.

### Metabolomics raw data processing

Raw Bruker .d files were imported into MZmine (v. 4.9.14) and processed with an LC-QTOF workflow in positive ionization mode (Schmid *et al*., 2023). Mass detection was performed with the centroid algorithm, followed by ADAP chromatogram building, deconvolution, isotope grouping and alignment across samples using the Join Aligner module (m/z tolerance 10 ppm). Ion identity networking was used to annotate adducts and in-source fragments. MS² spectra were exported in MGF format for annotation with SIRIUS 6.3.3 (Dührkop *et al*., 2019). A total of 13,282 features were detected across the three batches.

### Metabolomics preprocessing and normalization

All preprocessing steps were performed in R v4.4.2. Features were retained if present in > 50% of replicates in at least one biological group (species × treatment × substrate × time point), yielding 6,895 features. A blank filter (sample/blank ratio ≥ 5) retained 5,261 features. Intra-batch signal drift was corrected using QC-based Random Forest Signal Correction (QC-RFSC, ntree = 500), reducing the median QC coefficient of variation from 40.7% to 28.7%. Inter-batch comparability was confirmed by Pearson correlation of QC median intensities (r = 0.997, 0.972 and 0.975). Two internal standards were spiked into all samples for normalization: isoproturon (RT 7.87 min) and L-carnitine-d9 (RT 0.609 min). L-carnitine-d9 eluted in the void volume and was not used for normalization; isoproturon, well retained, was used as the normalization reference. Eight normalization strategies were compared on QC samples (**Figure S1**); although sum-based normalization gave marginally lower median QC CV (3.86%; vs 5.12% for IS+glog), internal standard (IS)-based normalization with generalized log transformation was retained for downstream analyses as it corrects for matrix effects and electrospray ionization drift that sum-based methods cannot address. The seven matched isotopologue features of both internal standards were removed prior to statistical analyses. Technical replicates were averaged, resulting in 81 biological replicates and 2,350 features with QC CV < 30% retained for downstream analyses.

### Metabolomics structural annotation

MS² spectra were annotated with SIRIUS 6.3.3 (Dührkop *et al*., 2019) using the sequential workflow: molecular formula prediction (10 ppm tolerance, [M+H]⁺ adduct, CHNOPS elements), network-based re-ranking (ZODIAC) (Ludwig *et al*., 2020), structure identification (CSI:FingerID against Bio and PubChem databases) (Dührkop *et al*., 2015), and chemical class prediction (CANOPUS with ClassyFire and NPClassifier (NPC) ontologies) (Dührkop *et al*., 2021). Approximately 32 % of features received a putative structural identification and 65 % a chemical class assignment.

### Library preparation and sequencing of bacterial 16S rRNA gene communities

The V3-V4 hypervariable region of the bacterial 16S rRNA gene was amplified from DNA and from cDNA obtained from the co-extracted RNA, using the primer pair 341F (5′-CCTACGGGNGGCWGCAG-3′) and 785R (5′-GGATTAGATACCCBDGTAGTC-3′) (Klindworth *et al*., 2013). Libraries were prepared using a two-step PCR approach as described by Darriaut *et al*. (2026). Briefly, the first PCR was performed in duplicate in a 25 µL reaction volume containing 0.2 µM of each primer, 2.5 µL of 10X TransTaq HiFi PCR buffer, 1 mM dNTPs, 0.1 µL of BSA (10 mg mL⁻¹), 2 µL of standardized DNA or cDNA (1 ng µL⁻¹), and ultrapure water. Amplicon quality was verified by electrophoresis on a 1 % agarose gel, and duplicates were pooled prior to normalization, barcoding, multiplexing, and sequencing at the EcogenO core facility (OSERen, Rennes, France) using the Illumina MiSeq platform (2 × 300 bp paired-end). A total of 356 rhizosphere and bulk soil samples and 272 root samples were sequenced across the total (DNA) and potentially active (cDNA) fractions of the community, hereafter DNA and cDNA fractions.

### Processing of 16S rRNA sequences

A total of 23,029,225 raw read pairs were generated. Sequence processing was performed using FROGS v4.2.0 (Escudié *et al*., 2018) implemented on the Galaxy platform. Read pairs were assembled using VSEARCH v2.17.0, retaining only merged pairs. After primer trimming with Cutadapt v2.10 and length filtering (100-600 bp), sequences containing ambiguous bases were discarded, yielding 11,884,151 high-quality reads. Chimeric sequences were removed using VSEARCH, and amplicon sequence variants (ASVs) were delineated using Swarm (d = 1, fastidious option). ASVs were filtered at a minimum relative abundance threshold of 0.001 %, yielding 8,686 ASVs. Taxonomic assignment was performed by BLAST against the SILVA 138.2 database. ASVs assigned to unclassified phyla or flagged as multi-affiliation were removed. Rarefaction was applied at 10,000 reads for rhizosphere, bulk soil and root DNA samples, using “rarefy_even_depth” from *phyloseq* (v1.56.0), because the 628 samples (rhizosphere, bulk soil and roots, DNA and cDNA) were multiplexed together, which limited the sequencing depth per sample. Root cDNA samples were not analysed because of low sequencing depth and incomplete replication after filtering (**Figure S2**).

### Statistical analyses of microbial communities

All analyses and graphs were performed in R (v4.6.1) using RStudio (2025.09.2+418), *phyloseq* (v1.56.0), *vegan* (v2.7-3), *DESeq2* (v1.52.0) and *microbiome* (v1.28) packages. Figures were generated with *ggplot2* (v4.0.2), *ggthemes* (v5.2), *ggpubr* (v0.6.3), *gridExtra* (v2.3) and *cowplot* (v1.2.0) packages.

Alpha diversity indices (Shannon entropy, observed ASV richness) were computed as the mean of 100 independent rarefaction iterations at the rarefaction depth (10,000 reads for rhizosphere, bulk soil, and root DNA). Because a single random subsampling yields a diversity estimate that depends on which reads are drawn, we averaged 100 draws per sample to obtain a stable value (Cameron *et al*., 2021). Library size normalization was required given the 11- to 42-fold disparity in sequencing depth across samples. Alpha diversity was compared between treated and untreated samples within each tree species × time point by pairwise Wilcoxon rank-sum tests with Benjamini-Hochberg (BH) correction. Beta diversity was assessed using Bray-Curtis dissimilarity with PCoA ordination and PERMANOVA using “adonis2” from *vegan* (n = 999 permutations, by = “margin”) on a single rarefied dataset, as ordination patterns have been shown to be robust to single rarefaction at comparable depths (Cameron *et al*., 2021).

Homogeneity of multivariate dispersions was tested using “betadisper”. Differential abundance between treated and untreated samples was assessed using *DESeq2* with poscounts normalization, which does not require rarefaction (Wald test, poscounts size factor estimation), with BH correction applied to p-values; ASVs with adjusted p < 0.05 were considered differentially abundant, with an effect-size filter of |log₂FC| > 0.5 for rhizosphere communities and |log₂FC| > 1 for root DNA. For display in figures, significant ASVs were collapsed to the one with the largest |log₂FC| per genus and condition. Congruence between total (DNA) and active (cDNA) community structures was assessed by Procrustes analysis using “protest” (n = 999 permutations) on samples matched by unique sample identifier. Procrustes analysis compared the geometry of two ordinations, with M² as the residual sum of squares after optimal rotation (0 = perfect congruence, 1 = none), and r the associated correlation. The log₂ ratio of cDNA to DNA relative abundance was calculated at genus level to identify metabolically active taxa.

Co-occurrence networks were built per tree species × treatment (time points pooled) from Spearman correlations between genera, retaining edges with |r| > 0.6 and p < 0.05. Community structure was obtained by Louvain modularity using “cluster_louvain” from igraph (v2.3.3). Within-module (Zi > 2.5) and among-module (Pi > 0.62) connectivity were computed following Guimerà and Amaral (2005) for context, but keystone taxa were defined as network nodes whose degree or betweenness centrality exceeded the network mean by more than two standard deviations. On these dense networks the Pi and Zi thresholds classified an implausibly large fraction of nodes as connectors (up to 72 % in the least modular network), making the role-based criterion non-discriminant.

Putative ecological functions were inferred from genus-level taxonomy with the FAPROTAX database using “trans_func” from *microeco* (v2.3.0). For each function, treated and untreated relative abundances were compared by Wilcoxon rank-sum tests per tree species × time point × fraction, with BH correction within each tree species × time point × fraction. Log₂ fold changes were computed with a pseudocount of half the smallest non-zero relative abundance.

To assess whether the inoculated bacterial species (*Azotobacter chroococcum* and *Paenibacillus mucilaginosus*) established detectable populations, the V3-V4 region was extracted *in silico* from the RefSeq 16S rRNA gene sequences of these strains using the 341F/785R primer pair and compared against ASV representative sequences by global-local pairwise alignment (match = 1, mismatch = -1, gap opening = -8, gap extension = -2). Taxonomic assignment of candidate ASVs was confirmed against the SILVA 138.2 database. ASVs with ≥ 97 % identity were considered candidate matches. ASVs assigned to *Pseudomonas* by SILVA but matching *Azotobacter* references were considered false positives due to the known phylogenetic proximity of both genera within *Pseudomonadaceae*.

### Root metabolome statistical analysis

Treatment discrimination of the root metabolome was assessed per tree species by PLS-DA using “plsda” from the *mixOmics* package (v6.36.0), fitted separately for each tree species on soil-grown plants and for hornbeam on potting soil-grown plants, with variable importance in projection (VIP) scores, and validated by repeated 3-fold cross-validation (50 repeats; balanced accuracy per component). Feature-level effects were tested by two-way ANOVA (treatment × time) per feature; priority features were defined as VIP > 1 combined with a significant treatment or treatment × time effect (p < 0.05). Metabolome structure was tested by PERMANOVA on Euclidean distances of normalised intensities using “adonis2” (999 permutations, by = “margin”), per tree species on soil-grown plants (treatment × time) and for hornbeam across substrates (treatment, substrate and time).

### Multi-omic integration

Metabolome-microbiome integration was performed on 18 condition centroids (3 tree species × 2 treatments × 3 time points, nursery excluded). Congruence was assessed by Procrustes analysis (“protest” function, 999 permutations) between the metabolomic PCA and the microbial PCoA (Bray-Curtis), and by Mantel tests (“mantel” function, Spearman, 999 permutations) between metabolomic Euclidean and microbial Bray-Curtis distances, both globally and partially controlling for tree species and time. Supervised integration used DIABLO from *mixOmics* package (v6.36.0) using “block.splsda” predicting tree species from three blocks (priority metabolites, DNA genera, cDNA genera); the number of features per block and component (keepX) was tuned by leave-one-out cross-validation (“tune.block.splsda”, balanced error rate, centroid distance), retaining the most parsimonious solution within 0.02 BER of the optimum. Cross-omic links were drawn between selected features at |r| ≥ 0.6 (inter-block). Feature-level co-variation was quantified per tree species and fraction (18 pots) as Spearman correlations (|r| ≥ 0.6, p < 0.05) between priority metabolites and treatment-responsive genera, with BH correction within tree species × fraction; these are reported as observed association patterns (co-response to treatment included), and a sensitivity analysis additionally controlled for treatment and time.

## Results

### Inoculation reduces seedling biomass in all three tree species

Treated oak seedlings were less vigorous than untreated ones, with paler foliage ( **Figure 2A**). At month 4 they were shorter (aerial length 82.6 vs 104.8 cm, p < 0.001) and lighter (fresh biomass 124.6 vs 144.6 g, p = 0.013; **Figure 2B)**. In Douglas fir, treatment increased root length at month 2 (10.7 vs 7.2 cm, p = 0.012) but reduced fresh biomass at month 4 (71.6 vs 90.5 g, p = 0.004). In hornbeam, treatment reduced fresh biomass at month 4 in both field soil (91.3 vs 123.7 g, p < 0.001) and potting soil (100.4 vs 120.7 g, p = 0.006), and treated plants did not differ between substrates (p = 0.106). Trunk diameter did not respond to treatment.

**Figure 2:**
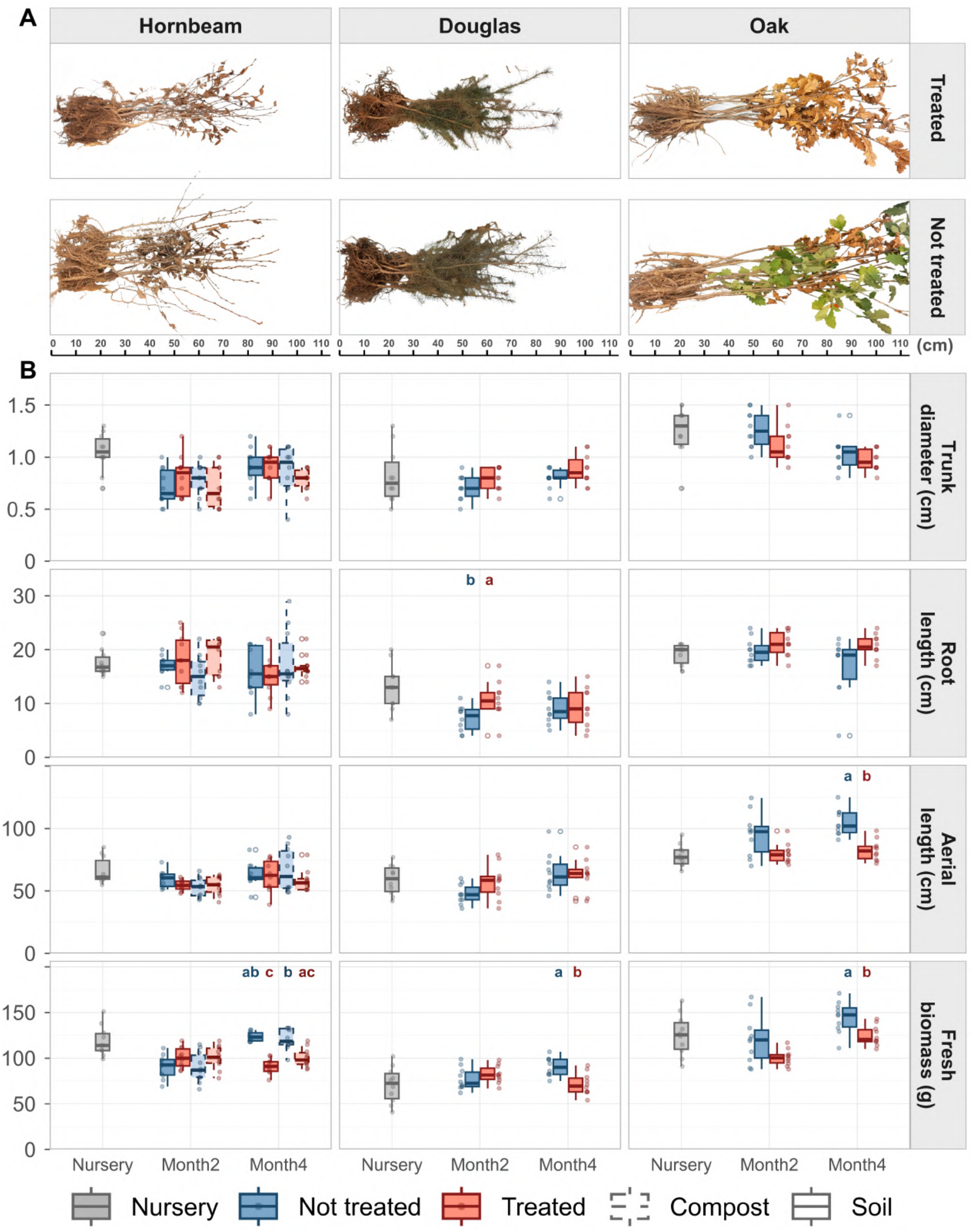
Phenotypic responses to the biostimulant treatments over time. (**A**) Pictures of the seedlings at month 4. (**B**) Trunk diameter, root length, aerial length and fresh biomass of hornbeam, Douglas fir and oak at nursery, day 1, month 2 and month 4 (n = 10 per group; points are individual plants). Blue = untreated, orange = treated, grey = nursery. For hornbeam, solid boxes are soil and dashed boxes are potting soil; Douglas fir and oak were grown in soil only. Letters show pairwise Wilcoxon tests (BH) within each tree species and time point, displayed when Kruskal-Wallis p < 0.05.

### Rhizosphere bacterial communities responded in a tree species-specific way

Both inoculants were found among the 7,273 rhizosphere amplicon sequence variants (ASVs) retained after removing bulk-soil-only and low-abundance variants. ASV_662 matched the three *A. chroococcum* RefSeq references at 99.5–99.8 % identity, and ASV_448 the two *P. mucilaginosus* references at 98.8–100 %, both confirmed by SILVA taxonomy (**Table S2**). Both were significantly enriched in treated rhizospheres in most tree species × time point combinations, more consistently in active (cDNA) than in total (DNA) communities, whereas root colonisation remained marginal (**Figure S3**). In unplanted pots, both were detected mainly in treated pots in the cDNA fraction (*A. chroococcum* in 10 of 18 treated vs 4 of 18 untreated samples, *P. mucilaginosus* in 17 of 18 vs 9 of 18; **Figure S4A**). Both also appeared at low read counts in nursery rhizospheres and in some untreated samples.

In bulk soil and bulk potting soil (unplanted pots), treatment had little effect on bacterial communities (PERMANOVA R² = 0.07 to 0.14) and was significant only in cDNA (bulk soil p = 0.042, bulk potting soil p = 0.001; **Figure S4B**). Time had a much larger effect in untreated pots (R² = 0.54 to 0.67, p ≤ 0.003). In bulk soil, treatment raised DNA-based Shannon diversity (p_BH = 0.008), mostly at day 1 (5.75 vs 5.40). Only two ASVs, both in the cDNA fraction, were differentially abundant between treated and untreated bulk samples, against 323 in the soil rhizosphere (**Table S3**).

Rhizosphere communities were dominated by *Pseudomonadota* (50.7 % in DNA, 44.6 % in cDNA) and *Actinomycetota* (16.0 and 14.9 %), followed by *Acidobacteriota* and *Chloroflexota* in DNA and by *Myxococcota* and *Bacillota* in cDNA (**Figure 3A**). The largest shifts under treatment were a lower share of *Pseudomonadota* in oak DNA (43.2 vs 66.1 %) and a higher share in hornbeam cDNA (55.1 vs 33.8 %), where *Bacillota* decreased (4.7 vs 16.6 %). Treatment effects on alpha diversity differed between tree species, fractions and substrates (**Figure 3A**). In the DNA fraction, treatment reduced Shannon index and richness in Douglas fir at day 1 and month 2, increased both in oak at all three time points (p < 0.05), and had no effect in hornbeam. In the cDNA fraction, treatment reduced Shannon diversity at day 1 in Douglas fir and oak (p < 0.05), which recovered by month 2, and had, again, no effect in hornbeam. In potting soil-grown hornbeam, DNA Shannon increased under treatment at day 1 (6.20 vs 5.47, p < 0.05) and then decreased at month 2 and month 4 while cDNA Shannon decreased at day 1 (4.30 vs 5.82, p < 0.05) and month 2, and recovered at month 4 (**Figure S5A**).

**Figure 3:**
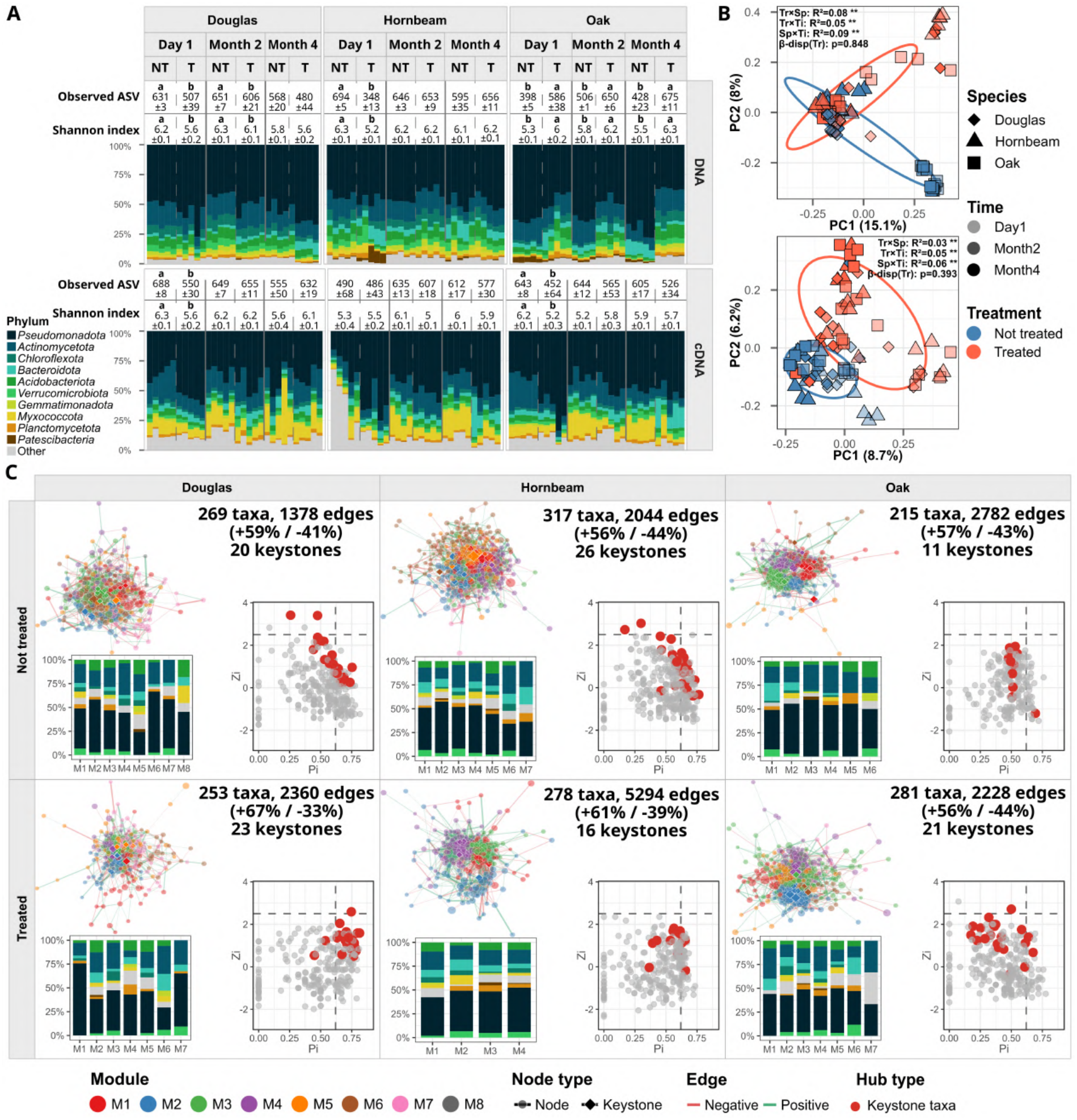
Rhizosphere bacterial communities per tree species, treatment and time point. (**A**) Phylum composition of the DNA and cDNA fractions, with observed ASV richness and Shannon index (mean ± SE, n = 4-5 per group); letters show pairwise Wilcoxon tests (BH) within each tree species × time point, and nursery samples are in grey. (**B**) PCoA of Bray-Curtis dissimilarities for DNA (top) and cDNA (bottom), with 95 % confidence ellipses per treatment and PERMANOVA R² (999 permutations; Tr = treatment, Sp = tree species, Ti = time; * p < 0.05, ** p < 0.01). β-disp(Tr) = test of homogeneity of multivariate dispersions between treatments (betadisper). ( **C**) DNA co-occurrence networks per tree species and treatment (Spearman, |r| > 0.6, p < 0.05), with module composition and Zi-Pi plots. Node size = mean relative abundance. Keystone taxa (degree or betweenness ≥ mean + 2 SD) are shown with full opacity, and in red on Zi-Pi plots. Edge colour = correlation sign.

All three pairwise interactions (treatment × tree species, treatment × time, tree species × time) were significant in both fractions (PERMANOVA, all p = 0.001; **Figure 3B**). In DNA, tree species × time explained the most variance (R² = 9.1 %), followed by treatment × tree species (R² = 7.8 %) and treatment × time (R² = 5.4 %). These values were lower in cDNA (tree species × time R² = 5.7 %, treatment × time R² = 4.7 %, treatment × tree species R² = 3.3 %). In the additive model, all three main effects were significant in both fractions (DNA: treatment R² = 0.032, tree species R² = 0.089, time R² = 0.053; cDNA: treatment R² = 0.048, tree species R² = 0.050, time R² = 0.084, respectively; all p ≤ 0.002). In hornbeam grown in soil and potting soil, treatment, substrate and time all structured the communities, with similar effect sizes in both fractions (DNA: treatment × time R² = 0.05, treatment × substrate R² = 0.03, substrate × time R² = 0.10; cDNA: R² = 0.06, R² = 0.03 and R² = 0.06, respectively; all p ≤ 0.05; **Figure S5B**).

The number of differentially abundant ASVs depended on tree species and time (DESeq2, padj < 0.05, |log₂FC| > 0.5; **Figure S6**; **Table S3**). In DNA, responses were strongest in oak at all time points (day 1: 33 depleted and 12 enriched ASVs; month 2: 55 and 33; month 4: 53 and 33) and in hornbeam at day 1 (36 and 45), and weaker in Douglas fir (day 1: 10 and 18; month 4: 10 and 30). In cDNA, responses were mostly enrichments at day 1 (Douglas fir: 1 depleted and 10 enriched; hornbeam: 6 and 22; oak: 13 and 18) and persisted at month 4 in hornbeam (7 and 8) and oak (4 and 11), whereas Douglas fir no longer responded. Across conditions, depleted ASVs were mostly assigned to *Alphaproteobacteria* (75 depleted vs 36 enriched, nine combinations) and *Burkholderiales* (31 vs 16, 11 combinations), including *Massilia* (five ASVs, mean log₂FC -4.26), and to *Microbacteriaceae* (6 vs 2). Enriched ASVs were mostly assigned to *Gammaproteobacteria* (114 enriched vs 72 depleted, 13 combinations), *Micropepsaceae* (11 ASVs, all enriched), *Puia* (eight ASVs, +3.94), *Pseudolabrys* and *Kribbella* (three ASVs each, +5.67 and +4.91). *Acinetobacter* ASVs were enriched at day 1 in all three tree species but depleted in Douglas fir at month 4. *Rhodanobacter* (12 depleted, 9 enriched) and *Streptomyces* (4 and 4) responded in both directions, *Rhodanobacter* being depleted in oak and enriched in Douglas fir at month 4. In oak only, *Novosphingobium* (11 ASVs) and *Rhizobium* (9 ASVs) were depleted at all three time points (log₂FC -5.4 to -2.6). Most responsive ASVs belonged to *Pseudomonadota* (147 depleted, 150 enriched), followed by *Actinomycetota* (39 and 29). In potting soil-grown hornbeam, responses peaked at day 1 and month 2 (DNA: 71/36 and 41/21; cDNA: 23/20 and 28/23 depleted/enriched). *Gammaproteobacteria* ASVs were mostly enriched (45 vs 30), whereas GTL1, *Sphingobacterium*, *Acidothermus* and *Pedobacter* ASVs were depleted (**Figure S5C**; **Figure S6**).

Congruence between DNA and cDNA community structure (Procrustes) was strongest in oak (M² = 0.468, r = 0.729, p = 0.001), intermediate in hornbeam (M² = 0.775, r = 0.474, p = 0.008) and weakest in Douglas fir (M² = 0.864, r = 0.368, p = 0.040). It was stronger in potting soil-grown than in soil-grown hornbeam (M² = 0.667, p = 0.001; **Figure S5D**).

Treatment changed the co-occurrence networks of rhizosphere bacterial genera (DNA, time points pooled) in a tree species-dependent way (Spearman, |r| > 0.6, p < 0.05; **Figure 3C**; **Table S4**). On these dense networks, the Zi-Pi thresholds classed up to 72 % of nodes as connectors, so keystone taxa were defined by degree or betweenness. The treated hornbeam network was the most connected (5,294 edges, density 0.138), more than twice the untreated one (2,044 edges, 0.041). Treatment increased the proportion of positive edges in Douglas fir (67.4 vs 58.7 %) and hornbeam (60.9 vs 56.3 %) but not in oak (55.7 vs 57.3 %). It also reduced modularity in Douglas fir (0.298 vs 0.444) and hornbeam (0.230 vs 0.415). In potting soil-grown hornbeam, the treated network had 69 % more edges despite fewer nodes (untreated: 207 taxa, 3,953 edges, 12 keystones; treated: 178 taxa, 6,694 edges, 9 keystones), and modularity dropped from 0.354 to 0.060 (**Figure S5E; Table S4**).

FAPROTAX identified 16 treatment-responsive putative functions (Wilcoxon, BH < 0.05), all in the DNA fraction and all in two tree species × time point combinations: hornbeam at month 2 and oak at month 4 (**Figure S7A; Table S5**). In both, treatment depleted chemoheterotrophy, fermentation, nitrogen fixation and nitrate reduction/respiration (log₂FC down to about -3.7). In oak, it also depleted hydrocarbon degradation. Respiration of sulfur compounds and sulfate respiration were depleted in treated hornbeam but enriched in treated oak. The most affected functions were the same in both species (**Figure S7B**).

### Treatment effects extended to root communities with tree species-dependent intensity

Root communities were analysed in the DNA fraction only, because sequencing depth of the root cDNA was too low (**Figure S8**). Treatment lowered Shannon diversity in Douglas fir roots at day 1 (p = 0.027) and raised it in hornbeam at day 1 (p = 0.027) and in oak at month 2 (p = 0.032) and month 4 (p = 0.027) (**Figure S8A**). Tree species structured root communities most (PERMANOVA R² = 0.263, p = 0.001), with smaller effects of treatment (R² = 0.077, p = 0.001) and time (R² = 0.028, p = 0.012; **Figure S8B**). In total, 500 ASVs responded to treatment (DESeq2, padj < 0.05, |log₂FC| > 1; **Figure S8C**; **Table S6**). *Pseudomonas* ASVs were enriched in treated roots of all three species (log₂FC up to +5.35), and *Novosphingobium* in oak roots at all three time points (up to +6.23) (**Table S6**). Compared with untreated plants, the treated hornbeam network gained edges (1,093 vs 418) and lost modularity (0.328 vs 0.614; **Figure S8D**; **Table S4**). Paired rhizosphere-root congruence analyses (Procrustes) showed three coupling patterns (**Figure S9**). Douglas fir kept tight congruence regardless of treatment (M² = 0.55–0.56, p ≤ 0.007). Hornbeam lost it under treatment (untreated M² = 0.72, p = 0.019; treated M² = 0.87, p = 0.262). Oak showed no significant congruence in either condition. In hornbeam roots, growing substrate (field soil vs potting soil) had a strong effect (R² = 0.265, p = 0.001) and treatment an additive one (R² = 0.093, p = 0.001).

### The biostimulant treatment depleted the root metabolome in all three tree species

At the start of the experiment (nursery and day 1), root metabolomes separated almost entirely by tree species (PCA; PERMANOVA R² = 0.681, p = 0.001; PC1 = 49.1 %, PC2 = 22.5 %), with no difference between nursery and day 1 (R² = 0.024, p = 0.98; **Figure 4A**).

**Figure 4:**
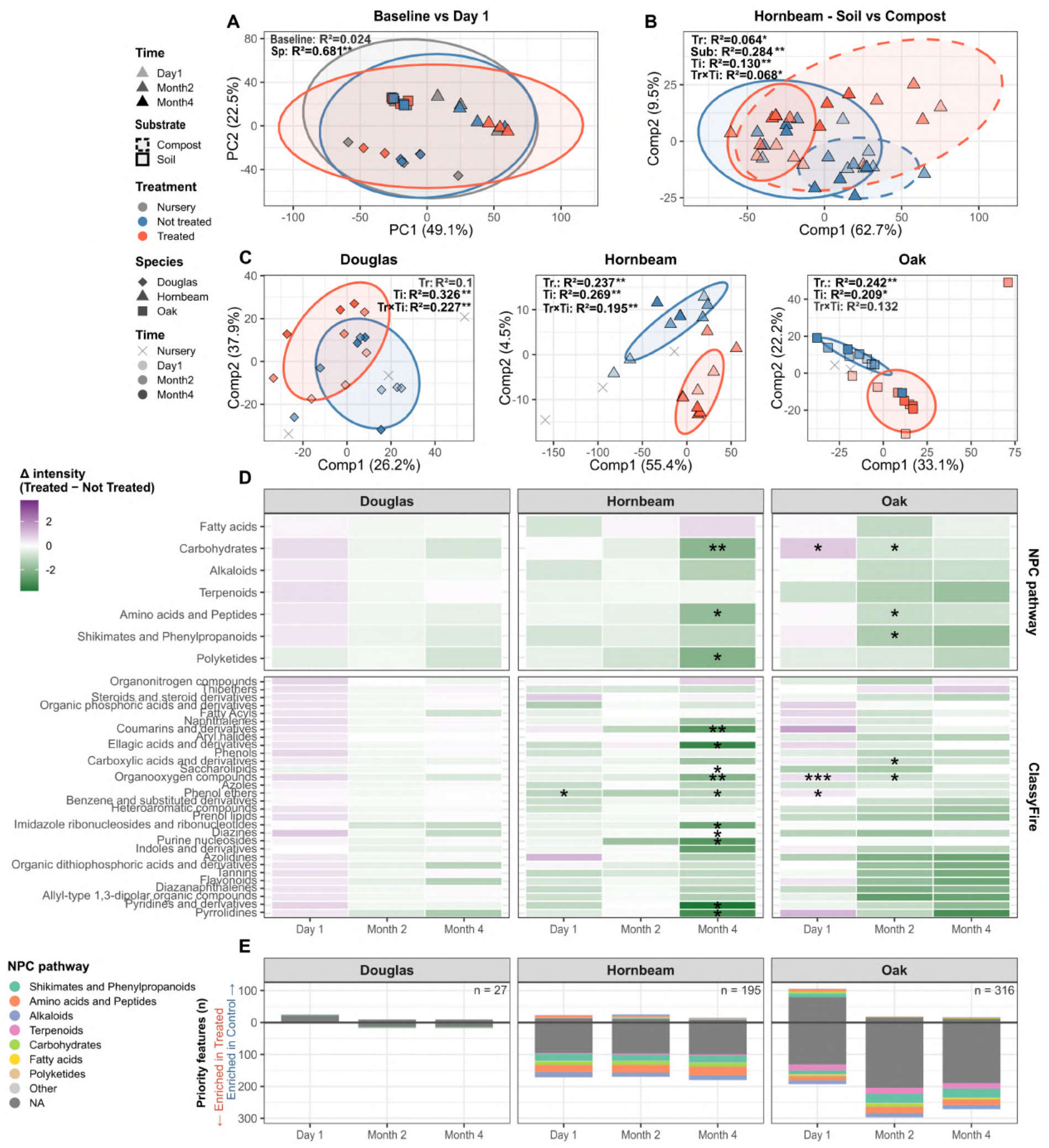
Root metabolome responses to the biostimulant. (**A**) PCA of nursery and day 1 samples (glog-normalised intensities), with 95 % confidence ellipses and PERMANOVA. (**B**) PLS-DA of hornbeam roots in field soil (solid ellipses) and potting soil (dashed ellipses), with PERMANOVA. (**C**) PLS-DA of treated vs untreated roots in soil-grown Douglas fir, hornbeam and oak. ( **D**) Mean intensity difference (treated – untreated) per NPC pathway and ClassyFire class (* p < 0.05, ** p < 0.01, *** p < 0.001). (**E**) Number of priority features higher in treated or untreated roots per tree species and time point (n = total priority features per species). Tr = treatment, Sp = tree species, Ti = time.

In hornbeam, biostimulant treatment, substrate and time had additive effects on the root metabolome, with no treatment × substrate interaction (PERMANOVA: treatment R² = 0.064, p = 0.013; substrate R² = 0.284, p = 0.001; time R² = 0.130, p = 0.001; treatment × substrate R² = 0.020, p = 0.23). The treatment × time interaction was significant (R² = 0.068, p = 0.042; **Figure 4B**).

In soil-grown plants, PLS-DA separated treated from untreated root metabolomes in oak and hornbeam (balanced accuracy at component 1: 0.72 and 0.66), but not in Douglas fir, where it was below chance level (0.38; **Figure 4C**; **Figure S10A**). Treatment was nonetheless significant in all three species (treatment × time PERMANOVA: Douglas fir R² = 0.100, p = 0.020; hornbeam R² = 0.237, p = 0.001; oak R² = 0.242, p = 0.003). Time had a larger effect than treatment in Douglas fir (R² = 0.326) and hornbeam (R² = 0.269), where the treatment × time interaction was also significant (R² = 0.227 and 0.195, p ≤ 0.005). In oak, treatment outweighed time (R² = 0.209) and the response was consistent over time (interaction p = 0.106).

On soil, priority features (variable importance in projection; VIP > 1, p < 0.05) numbered 27 in Douglas fir, 195 in hornbeam and 316 in oak (491 in total; 46 shared by at least two species, one by all three). Potting soil-grown hornbeam had 275 additional features (73 higher and 202 lower in treated roots; **Table S7**). Of these, 187 were assigned a chemical class by SIRIUS/CANOPUS (Douglas fir 4, hornbeam 87, oak 96), and 183 also received a putative structure. Shikimates and phenylpropanoids were the largest class (n = 53), followed by amino acids and peptides (49), alkaloids (33), terpenoids (24) and carbohydrates (21). Among shared features, catechin (F4669) was depleted in treated Douglas fir (ratio 0.92) and oak (0.77). So were Eschweilenol C (F7282; hornbeam 0.84, oak 0.88), a methoxy-nitro-benzodioxol derivative (F2537; 0.86 and 0.88) and a sulfur-containing dicarboxylic acid (F2464; 0.87 and 0.92; **Table S7**).

At the pathway level, responsive features were mostly depleted in treated roots (**Figure 4D**). In hornbeam, carbohydrates, polyketides, alkaloids and amino acids were significantly depleted at month 4, and phenol ethers and indole-containing features were enriched at month 2. In oak, carbohydrates were depleted from day 1 onwards, and flavonoid-related features at month 4. In soil-grown hornbeam and oak, priority features were more often higher in untreated than in treated roots (522 vs 63, 8.3-fold; 761 vs 142, 5.4-fold), whereas both directions were balanced in Douglas fir (38 vs 43; counts per feature and time point; **Figure 4E**). Comparing substrates in hornbeam, 128 priority features were specific to field soil, 67 were shared and 275 were specific to potting soil (**Figure S5F**); most were depleted under treatment in each set (124, 61 and 202). All 39 shikimate and phenylpropanoid features of the potting soil set, including the 28 absent from field soil, were depleted in treated roots.

### Multi-omic integration identifies tree species as the dominant structuring axis

Metabolome-microbiome congruence was tested on 18 condition centroids (3 tree species × 2 treatments × 3 time points). Procrustes analysis was significant for DNA (M² = 0.761, p = 0.018, r = 0.489) but not for cDNA (M² = 0.995, p = 0.980; **Figure 5A**).

**Figure 5:**
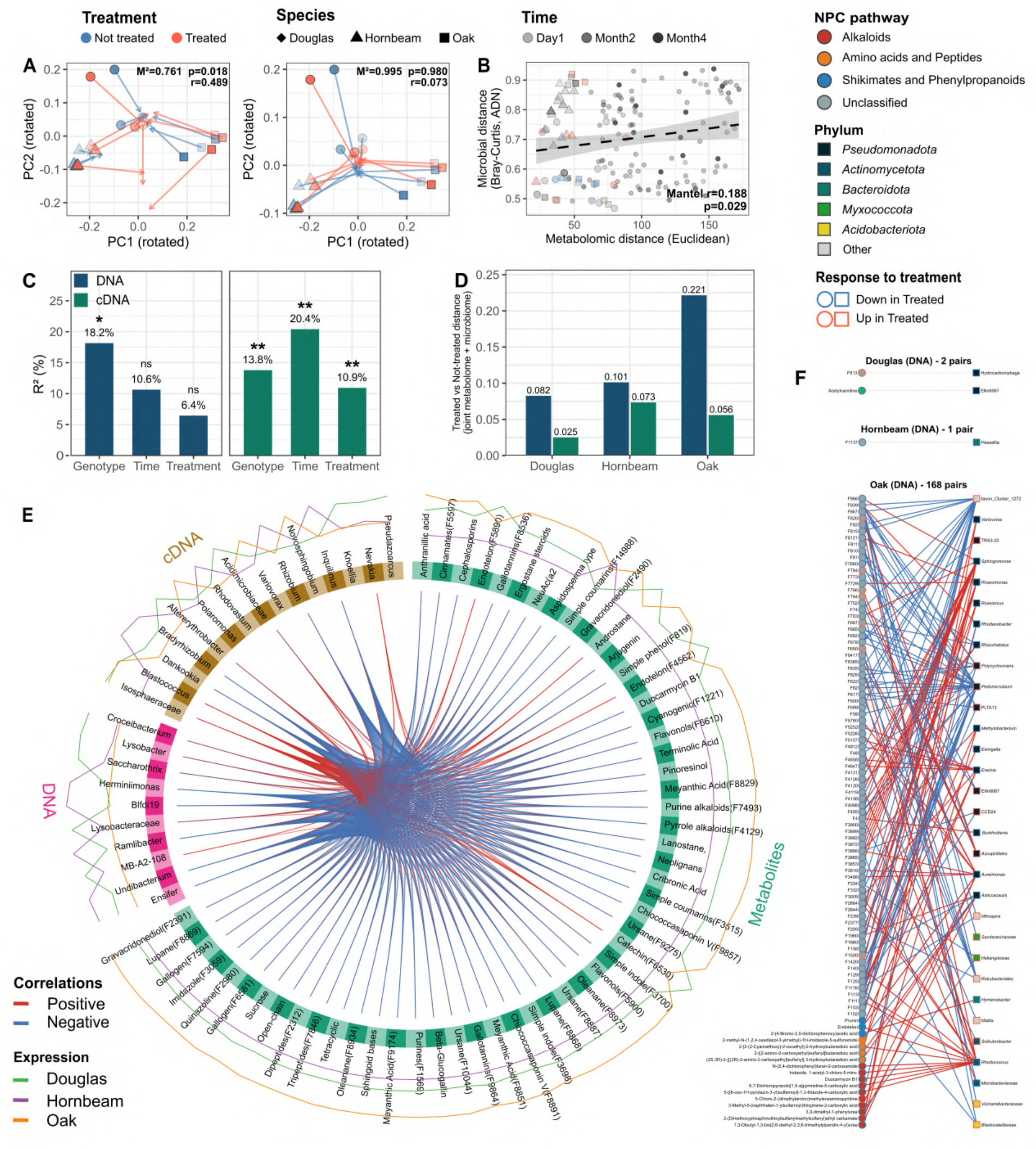
Integration of the root metabolome and rhizosphere microbiome on 18 condition centroids (3 tree species × 2 treatments × 3 time points). (**A**) Procrustes analysis of the metabolome PCA against the microbial PCoA (Bray-Curtis). Arrows link paired centroids, and M² is the residual sum of squares (999 permutations). (**B**) Mantel test between metabolomic (Euclidean) and microbial (Bray-Curtis) distances (Spearman, 999 permutations). (**C**) PERMANOVA marginal R² per factor for DNA and cDNA (by = “margin”, 999 permutations). (**D**) Distance between treated and untreated centroids per tree species in the joint metabolome-microbiome space, for DNA and cDNA. ( **E**) DIABLO circos of inter-block links (|r| ≥ 0.6) between the features selected in the three blocks. (F) Metabolite-genus co-variation networks (DNA) per tree species (Spearman |r| ≥ 0.6; solid edges = BH q < 0.05).

Mantel tests gave weak associations in DNA (r = 0.188, p = 0.029) and cDNA (r = 0.167, p = 0.052). Neither remained significant after controlling for tree species and time (DNA r = 0.165, p = 0.058; cDNA r = 0.119, p = 0.112; **Figure 5B**).

Tree species structured microbial centroids in both fractions (PERMANOVA, DNA R² = 0.182, p = 0.017; cDNA R² = 0.138, p = 0.006), whereas treatment structured only cDNA (R² = 0.109, p = 0.001; DNA R² = 0.064, p = 0.204; **Figure 5C**). In the joint metabolome-microbiome space, treatment moved oak furthest in DNA (distance between treated and untreated centroids 0.221, against 0.101 in hornbeam and 0.082 in Douglas fir), mostly along the microbial axes. In cDNA, it moved hornbeam furthest (0.073, against 0.056 in oak and 0.025 in Douglas fir; **Figure 5D**).

DIABLO latent components were strongly correlated between blocks (component 1 Spearman r = 0.84 metabolome-DNA, 0.98 metabolome-cDNA, 0.87 DNA-cDNA) and with tree species (metabolome 0.94, cDNA 0.94, DNA 0.87; **Figure S10B**). In leave-one-out cross-validation, the metabolome block discriminated tree species almost perfectly (5.6 % error at component 2), and the DNA and cDNA blocks less well (38.9 % each; **Figure S10C**). Cross-omic links were mostly negative correlations between terpenoid, shikimate/phenylpropanoid and alkaloid metabolites and *Pseudomonadota* genera. *Actinomycetota* and *Planctomycetota* also contributed in cDNA (**Figure 5E**).

In DNA, co-variation between priority metabolites and treatment-responsive genera (Spearman |r| ≥ 0.6) was concentrated in oak, with 168 BH-significant pairs (of 2,907 at nominal p < 0.05). Douglas fir and hornbeam showed only two and one nominal pairs, respectively, none of which remained significant after BH correction (**Figure 5F**). Controlling for time alone retained one pair in oak, between an unannotated feature eluting in the void volume (F1176) and *Polycyclovorans* (r = -0.91, p_BH = 0.023). Controlling for both treatment and time retained none.

## Discussion

### Established inoculants depleted root defence metabolites rather than priming them

Both *Azotobacter chroococcum* (ASV_662) and *Paenibacillus mucilaginosus* (ASV_448) reached detectable levels in treated rhizospheres of all three tree species. Both were more abundant in the cDNA than in the DNA fraction, suggesting that the inoculants remained active for at least two to four months, although introduced strains often decline rapidly (Kaminsky *et al*., 2019). This supports pairing DNA and RNA profiling in inoculation trials, because DNA alone also captures relic DNA from dead biomass (Lennon *et al*., 2018). Short V3-V4 reads cannot fully separate the inoculants from close native relatives, and several *Pseudomonas* ASVs shared 97 to 98 % identity with *A. chroococcum* (Rudra and Gupta, 2023). These relatives, together with carry-over between samples, probably explain the low counts in nursery and untreated samples. Both strains also persisted in unplanted pots, so they did not need roots to establish. The product itself barely changed the bulk community, and most of the rhizosphere response depended on the plant.

The two strains were chosen for nitrogen fixation and phytohormone production (*A. chroococcum*; Aasfar *et al*., 2021) and for phosphate and potassium solubilisation (*P. mucilaginosus*; Wang *et al*., 2023). None of these functions showed up clearly in the root metabolome. Amino acids and peptides, the second largest annotated class among priority features (49 of 187), were depleted rather than enriched, most clearly in hornbeam. Nitrogen supply by single PGPR strains has the opposite effect in tomato (Mhlongo *et al*., 2020) and wheat (Mashabela *et al*., 2022), where aromatic amino acids and their products accumulate. FAPROTAX reflects genus-level potential, not activity, but inferred nitrogen fixation and nitrate reduction also decreased in treated hornbeam at month 2 and in treated oak at month 4. A diazotroph inoculant should push these the other way, since diazotroph community structure is linked to nitrogen fixation activity in soil (Hsu and Buckley, 2009).

Regarding phytohormones, indole-containing features were enriched only in treated hornbeam at month 2, and no longer at month 4. This class also includes tryptophan-derived alkaloids and other indole compounds (Radwanski and Last, 1995), so it does not point specifically to indole-3-acetic acid.

Phosphorus and potassium could not be assessed. Reversed-phase acquisition in positive mode retains few of the polar, anionic metabolites linked to phosphate status, and neither element can be measured in an organic extract.

### Treated seedlings lost fresh biomass and root defence metabolites

At month 4, treatment reduced fresh biomass in all three species on field soil (-21 % in Douglas fir, -14 % in oak, -26 % in hornbeam) and in potting soil-grown hornbeam (-17 %). Treated oak were also shorter and had paler foliage. Introducing PGPR into managed systems, and nutrient-poor substrates, can have non-target and lasting effects on resident communities (Moore *et al*., 2022). Such shifts are common: 86 % of 108 inoculation studies reported community changes, and in 80 % of the studies with longitudinal data the community did not return to its initial state (Mawarda *et al*., 2020). This fits the plant-microbiome perturbation responses reviewed by (Trivedi *et al*., 2020). Comparable inoculation-driven restructuring of the diazotroph community has been documented in a multi-site maize field trial, where *Azospirillum lipoferum* inoculation significantly modified nifH community composition (Renoud *et al*., 2022). For bare-root seedlings, most reforestation losses occur during the first growing season (Bianchi *et al*., 2019), so a treatment that lowers biomass at this stage is a risk rather than a benefit.

In treated Douglas fir and oak, the depleted metabolites were mainly shikimates and phenylpropanoids (e.g. catechin and several flavonoid derivatives), while amino acids and peptides were depleted in hornbeam. In herbaceous plants, single PGPR strains usually enrich phenylpropanoids and flavonoids (Mhlongo *et al*., 2020; Mashabela *et al*., 2022). The phenylpropanoid pathway is the entry point to lignin, flavonoids, coumarins and condensed tannins, and it is induced by wounding, pathogen attack, UV, drought and nutrient limitation (Dixon and Paiva, 1995), while root metabolites also shape the recruitment of protective microbiota and the response to later stress (Hong *et al*., 2022). Treated seedlings may therefore leave the nursery with fewer chemical defences, and since priming has a fitness cost that pays off only when stress occurs (van Hulten *et al*., 2006), the treatment reduced growth without priming defences.

Two mechanisms, not mutually exclusive, could explain this depletion. First, bacteria may consume these compounds. For instance, Pseudomonas putida degrades quercetin and naringenin via protocatechuate (Pillai and Swarup, 2002), and coumarin-degrading rhizobacteria can increase their own root colonisation while leaving the host iron-deficient and less fit (Gu *et al*., 2026), the reverse of the role usually given to these exudates in shaping the microbiome (Stringlis *et al*., 2018). Because metabolites were measured in root tissue, this consumption would have to happen in or on the root; and root endophytes able to catabolise host specialised metabolites are known (Shimasaki *et al*., 2021). Treatment did change the root communities, with 500 responsive ASVs. *Pseudomonas* ASVs were enriched in treated roots of all three species. In oak roots, *Novosphingobium*, which breaks down plant phenolics including 4-coumarate (Perez *et al*., 2021), was enriched at all three time points, although it was depleted in the rhizosphere. In Douglas fir and oak, these enrichments came with catechin depletion. Second, the host may reduce its constitutive defence synthesis when it perceives a stable, non-pathogenic microbiome. Beneficial microbes are first recognised as invaders, but later dampen host defence responses (Zamioudis and Pieterse, 2012), and root commensal communities actively suppress root immunity (Teixeira *et al*., 2021). Isotope labelling of root carbon would be needed to separate the two mechanisms.

### Tree species drives multi-omic responses and rhizosphere-root coupling

The metabolome and microbiome were partly congruent, but this followed tree species and time rather than treatment. Host species sets the baseline of the root-rhizosphere system, even among distant European species (Staszel-Szlachta *et al*., 2024; Bibinger *et al*., 2026), and inoculation acts on top of it.

Paired rhizosphere-root Procrustes analyses showed three patterns. In Douglas fir, root communities tracked the rhizosphere regardless of treatment, as reported for Douglas fir roots, whose bacterial communities resemble rhizosphere soil communities of other conifers (Burke *et al*., 2008). In hornbeam, inoculation broke this coupling. The closest documented case is *Medicago truncatula*, where rhizobial strains differing in nitrogen-fixation efficiency reshaped the root endosphere more than the rhizosphere and tracked host growth (Lagunas *et al*., 2023). In oak, rhizosphere and root were decoupled in both treatments, consistent with the strong separation of these compartments across angiosperms (Fitzpatrick *et al*., 2018). Yet the oak root metabolome responded most to treatment (PERMANOVA R² = 0.24, 316 priority features), so the metabolic response did not require bacterial alignment between compartments. The link remains correlative: controlling for tree species and time made the metabolome-microbiome association non-significant (partial Mantel r = 0.165, p = 0.058), and only one metabolite-genus pair remained in the sensitivity analysis. Paired microbiome-metabolome studies in other trees have reported such couplings (Wang *et al*., 2026), but here they were largely explained by tree species and time.

These three patterns are consistent with the different community outcomes of a single formulation across species. Metabolite-genus co-variation was essentially restricted to oak.

### Substrate outweighs inoculation in hornbeam

In hornbeam, substrate explained more variance in the root metabolome (R² = 0.28) than treatment (R² = 0.06), with no treatment × substrate interaction. Soil properties are major filters of both microbial communities and plant metabolism (van der Heijden and Hartmann, 2016; Fierer, 2017). Treatment reduced biomass in the low-nutrient field soil (total N 0.09 %, available P_2_O_5_ 46 mg.kg^-1^, exchangeable K_2_O 77 mg.kg^-1^) and in the NPK-supplemented potting soil, so nutrient supply did not offset the cost of the treatment, although the root metabolome responded more in potting soil (342 priority features against 195 in field soil). In both substrates the response was mostly depletion, and all 28 potting soil-specific shikimate and phenylpropanoid features were depleted in treated plants. Substrate chemistry can change both the size and the chemical nature of PGPR and prebiotic responses (da Silva *et al*., 2022; Wang and Xu, 2026). During the nursery phase, adjusting the growing substrate may therefore give more predictable results than adding a biostimulant.

### Limitations and implications

Three limits temper our conclusions. First, metabolomics relied on three biological replicates per condition, each injected in technical triplicate, and correction for multiple testing within each tree species may have missed smaller effects, especially in Douglas fir. Second, rhizosphere communities and root metabolomes came from adjacent but distinct compartments, and their congruence was largely explained by tree species and time. The root community was profiled from the same root powder as the metabolome, but its low sequencing depth did not allow multi-omic integration. Deeper sequencing of this compartment would allow direct links to be tested, as in other tree systems (Wang *et al*., 2026). Third, four months in a greenhouse cannot capture later benefits such as drought or pathogen tolerance, which would require a challenge experiment after the nursery phase. In the field, the same formulation applied to Douglas fir was associated with altered nitrogen cycling, a decline in symbiotrophic fungi, branch dieback and poor establishment across different past land uses (Darriaut *et al*., 2026). Together, these results argue against the routine use of unscreened generalist biostimulants in temperate reforestation, and for approaches adapted to tree species and site.

## Conclusion

In Douglas fir, hornbeam and oak seedlings, a commercial prebiotic plus dual-strain probiotic treatment (*Azotobacter chroococcum* and *Paenibacillus mucilaginosus*) established and stayed active in the rhizosphere for four months, but did not improve growth. All three species lost biomass by month 4, and their root metabolomes were depleted in shikimate-derived defence compounds. Nitrogen fixation left no metabolic trace: amino acids and peptides decreased, and the inferred nitrogen-fixation potential fell. Phytohormone production left at most a transient indole signal in hornbeam, and phosphorus and potassium solubilisation could not be assessed. Bacterial and metabolic responses depended strongly on tree species and substrate, and microbiome-metabolome coupling was driven mainly by host identity and time. Generalist commercial biostimulants should not be applied to tree seedlings without prior testing, and their evaluation should rely on species- and substrate-specific trials with paired DNA and RNA tracking.

## Acknowledgments

The authors thank the following institutions for financial support: the INNO R&D Collaborative funding from La Région Bretagne [grant agreement 22005924] and the EcoTree company [grant agreement 266053]. The authors would like to thank Virginie Daburon and Achim Quaiser for their valuable help with molecular extractions at the molecular ecology platform (PEM, ECOBIO). The authors are grateful to Nathalie Lebris and Frédérique Pallois for their support at the ECOCHIM platform (OSERen). The authors thank David Rondeau for access to the mass spectrometry instrumentation of the SM2∼er platform (University of Rennes), where the LC-MS/MS acquisitions were performed. Thanks are also extended to Léa Piedigrossi, Mathilde Dano, and Kevin Hoeffner for their assistance during the potting sessions. The authors are particularly indebted to Thierry Fontaine-Breton and Rémi Bodiguel (ECOLEX, ECOBIO) for their essential and continuous support with greenhouse maintenance. The authors are most grateful to Biogenouest Genomics, AnaEE-Fr, and the EcogenO core facility of Rennes (OSERen) for their technical support, with special thanks to Antoine Peigné.

## Data availability

The 16S rRNA gene sequencing data generated in this study have been deposited in the NCBI Sequence Read Archive under BioProject accession PRJNA1534891. The untargeted root metabolomics data have been deposited in the MetaboLights repository under the study identifier MTBLS16297.

## CRediT authorship contribution statement

**Romain Darriaut**: Conceptualization, Data curation, Formal analysis, Investigation, Methodology, Project administration, Supervision, Validation, Visualization, Writing original draft, Writing review & editing. **Pauline Lenfant**: Investigation, Methodology, Validation, Writing review & editing. **Noémy Pietruszka**: Investigation, Methodology, Validation, Writing review & editing. **Marion Chorin**: Conceptualization, Investigation, Methodology, Resources, Validation, Writing review & editing. **Thomas Delhaye**: Conceptualization, Investigation, Methodology, Resources, Validation, Writing review & editing. **Céline Roose-Amsaleg**: Conceptualization, Formal analysis, Funding acquisition, Investigation, Methodology, Project administration, Resources, Supervision, Validation, Writing original draft, Writing review & editing. **Cécile Monard**: Conceptualization, Formal analysis, Funding acquisition, Investigation, Methodology, Project administration, Supervision, Validation, Writing original draft, Writing review & editing.

