## Supplementary Figures for "A commercial biostimulant depleted root defence metabolites in seedlings, with tree species-dependent microbiome responses"

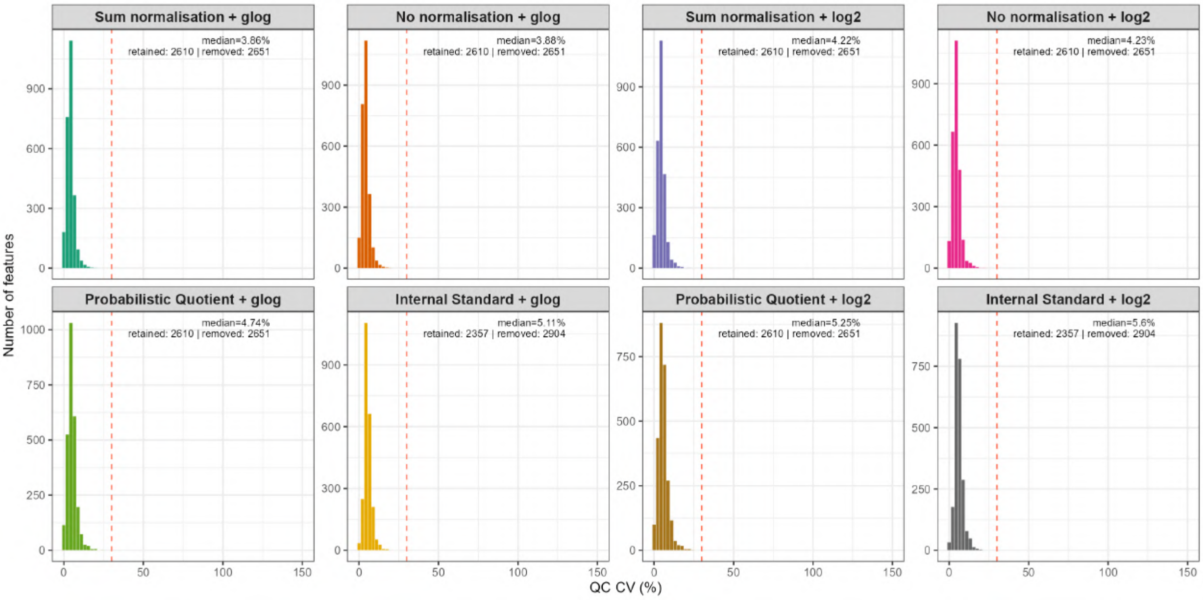


**Figure S1: Coefficient of variation (CV) of metabolomic features across pooled QC samples under eight normalisation strategies.** The dashed line marks the 30 % CV threshold used for feature retention. The median CV and the number of features below the threshold are given per strategy.

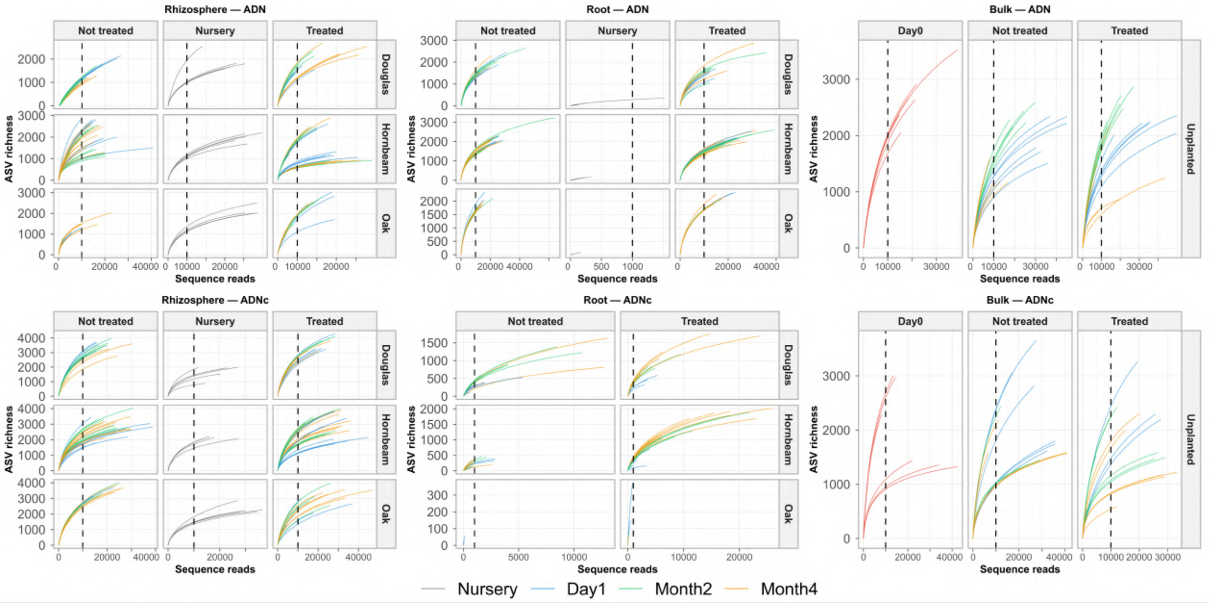


**Figure S2: Rarefaction curves of 16S rRNA gene reads per compartment and fraction.** Each curve is one sample, coloured by tree species. Dashed lines mark the rarefaction depth (10,000 reads; 1,000 reads). Root cDNA samples were excluded for insufficient sequencing depth.

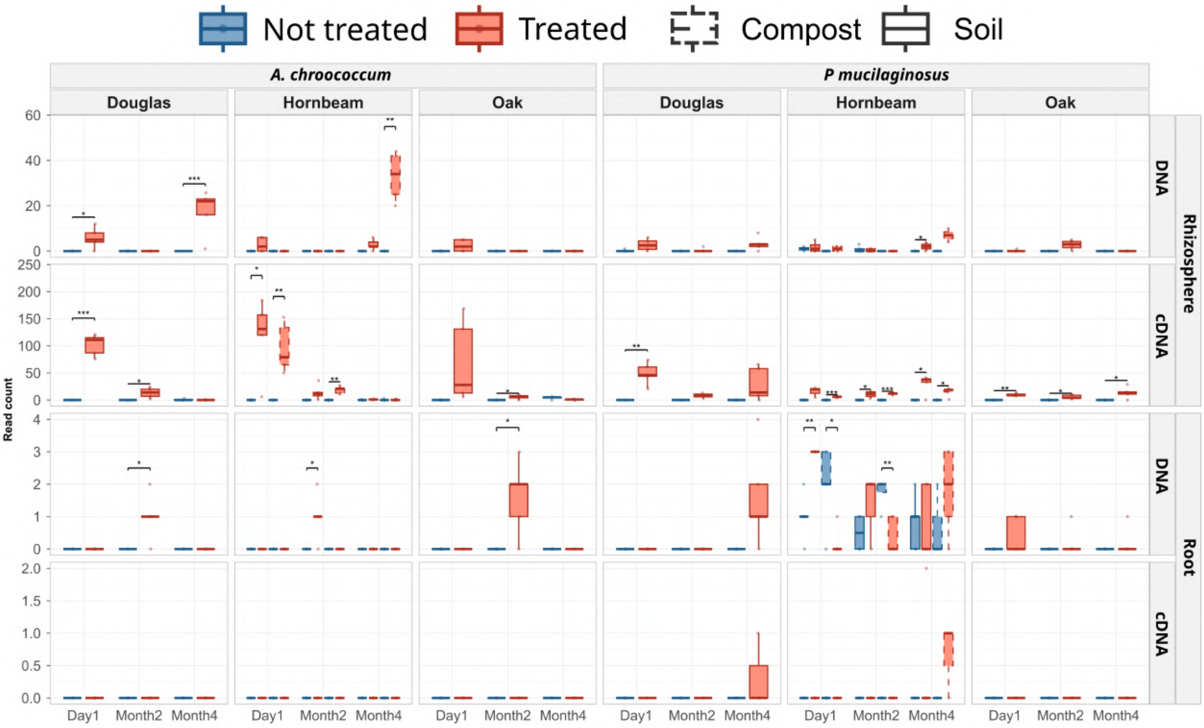


**Figure S3: Read counts of the inoculant ASVs in rhizosphere and root samples over time, in the DNA and cDNA fractions: ASV_662 (*A. chroococcum*, 99.5–99.8 % identity) and ASV_448 (*P. mucilaginosus*, 98.8–100 % identity).** Boxes show median and interquartile range. Outliers beyond 1.5 × IQR were excluded before testing. Brackets show treated versus untreated comparisons within each time point (Wilcoxon rank-sum test, BH; * $p < 0.05$, ** $p < 0.01$, *** $p < 0.001$). Dashed outlines indicate potting soil (hornbeam only).

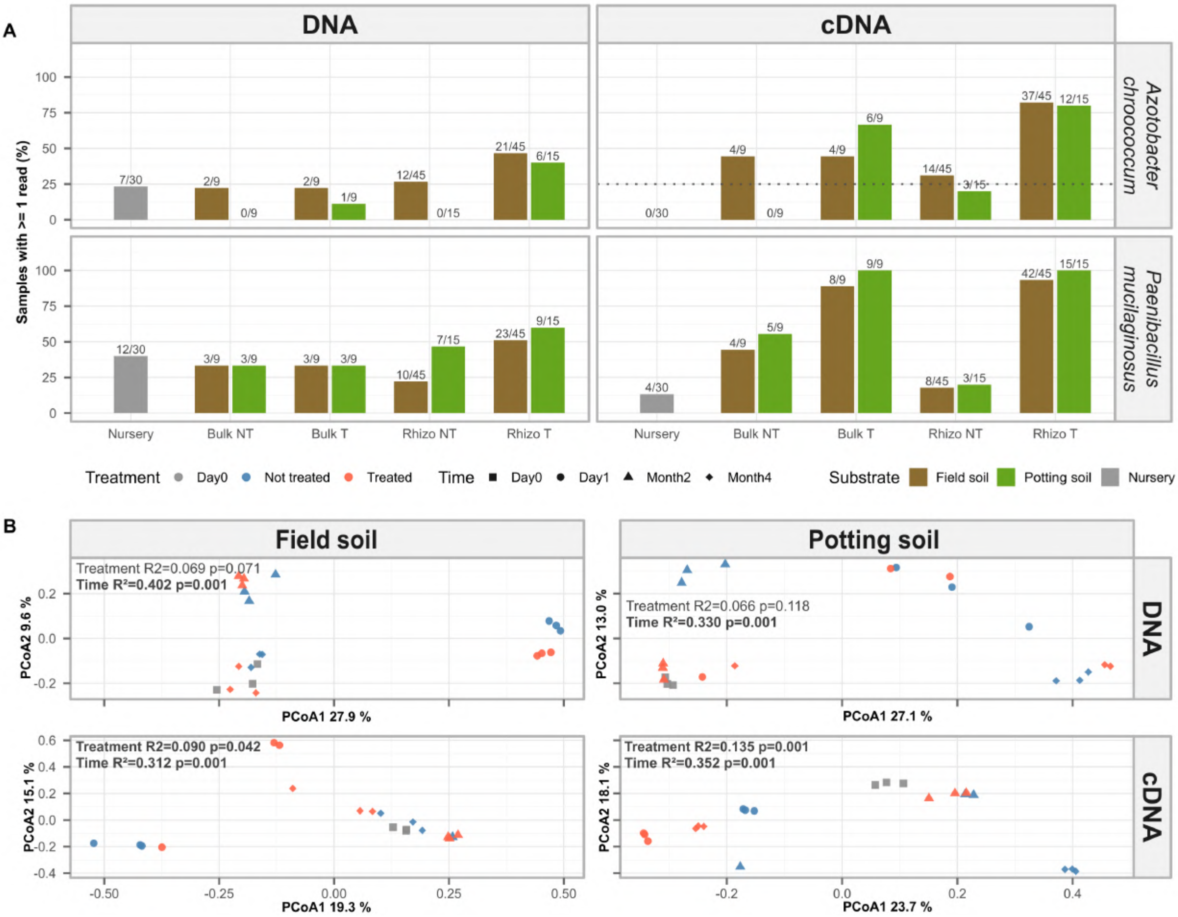


**Figure S4: Inoculant detection and bacterial communities in unplanted pots.** (**A**) Percentage of samples with at least one read of ASV_662 (A. chroococcum) or ASV_448 (P. mucilaginosus) in nursery rhizospheres, bulk soil and rhizospheres of untreated (NT) and treated (T) pots, with time points pooled. Numbers above bars give positive samples out of total samples. (**B**) PCoA of Bray-Curtis dissimilarities for the DNA and cDNA fractions in field soil and potting soil. $R^2$ and p-values for treatment and time come from additive PERMANOVA (999 permutations, by = “margin”).

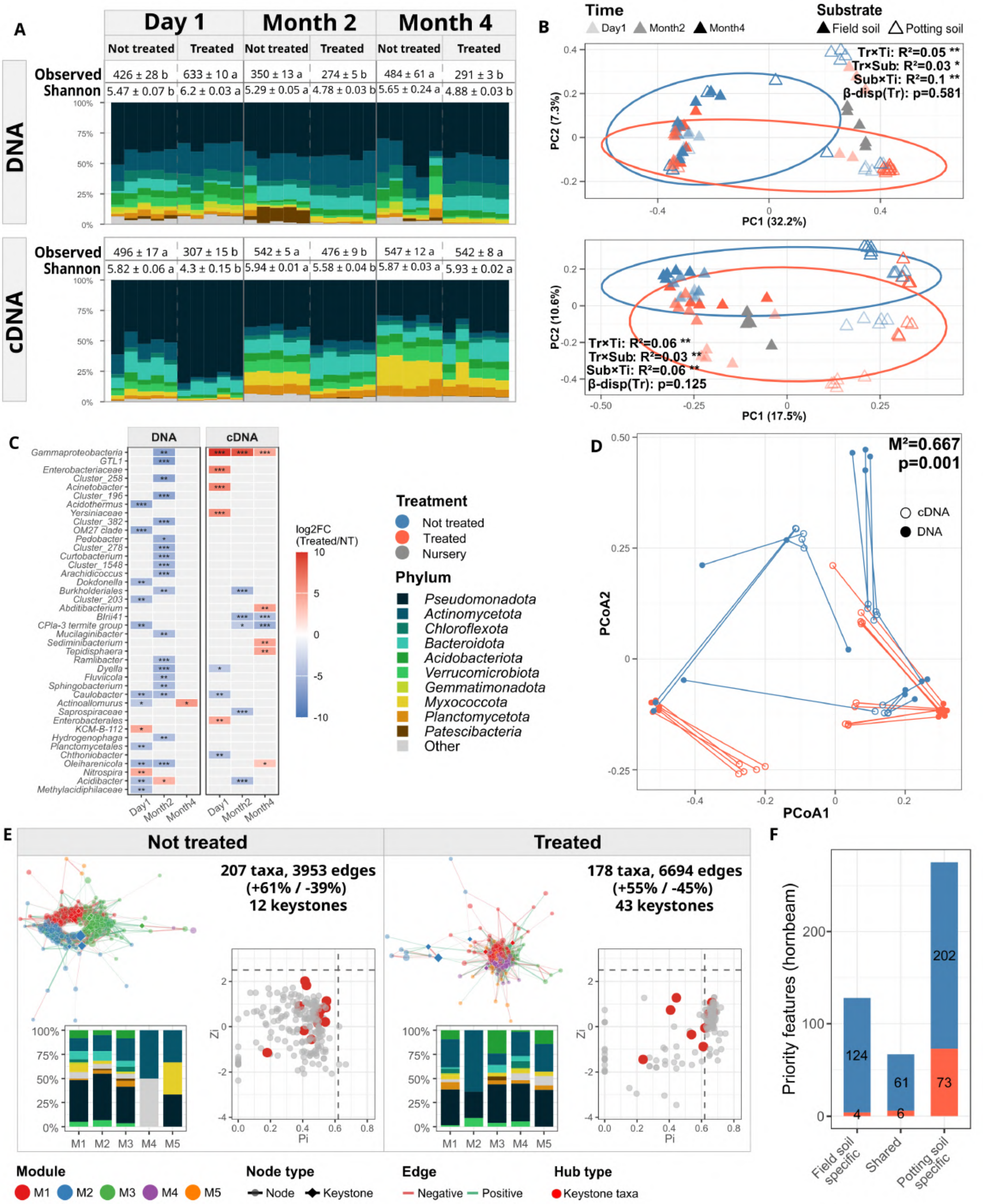


**Figure S5: Rhizosphere bacterial communities and root metabolome of hornbeam grown in potting soil.** (**A**) Phylum composition of the DNA and cDNA fractions, with Shannon index and observed ASV richness; letters show pairwise Wilcoxon tests (BH, $p < 0.05$) per time point. (**B**) PCoA of Bray-Curtis dissimilarities (95 % confidence ellipses) with PERMANOVA (999 permutations; Tr = treatment, Sub = substrate, Ti = time; * $p < 0.05$, ** $p < 0.01$, *** $p < 0.001$). (**C**) Top 40 differentially abundant taxa between treated and untreated (DESeq2, padj < 0.05, $|\log_2 FC| > 0.5$). For display, one ASV per genus and condition (largest $|\log_2 FC|$) is shown; all significant ASVs are listed in **Table S3**. (**D**) Procrustes analysis between DNA and cDNA ordinations (999 permutations; $M^2$ = residual sum of squares, r = congruence). (**E**) DNA co-occurrence networks of untreated and treated plants (Spearman, $|r| > 0.6$, $p < 0.05$), with module composition and Zi-Pi plots. Node size = mean relative abundance, and keystone taxa (degree or betweenness ≥ mean + 2 SD) are shown with full opacity and in red on Zi-Pi plots. Edge colour = correlation sign. (**F**) Number of priority metabolites specific to field soil, specific to potting soil or shared, split by direction in treated plants (soil direction shown for shared features).

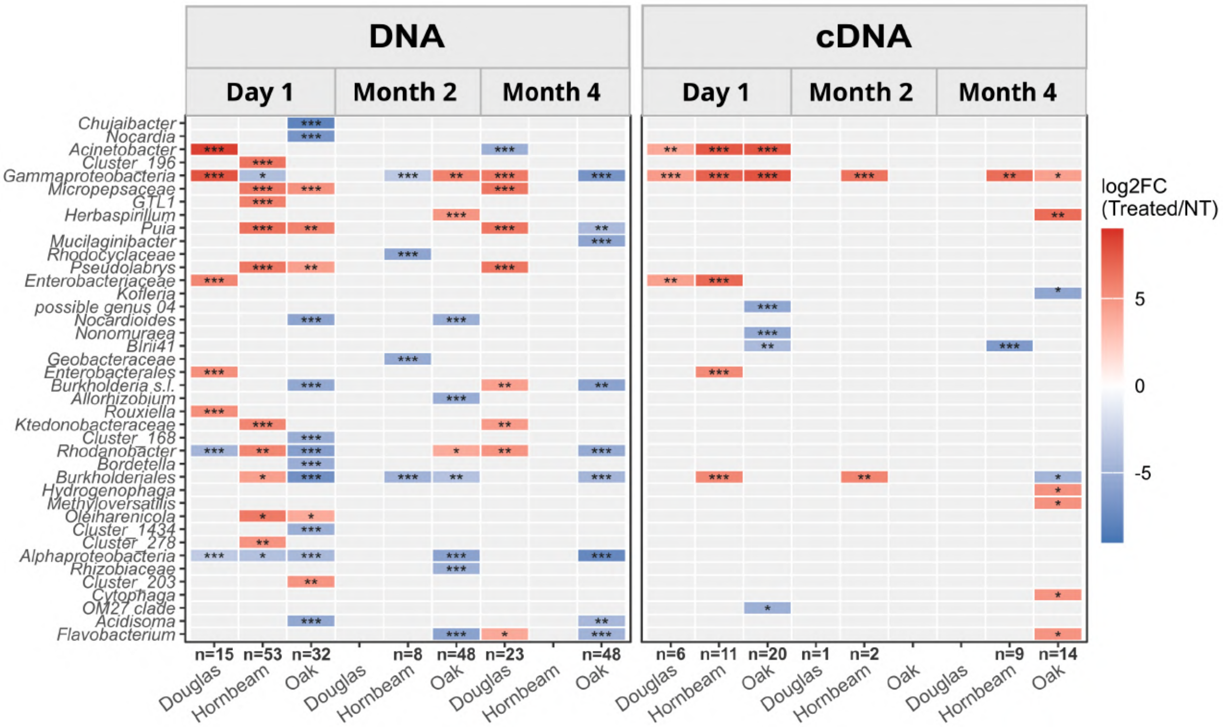


**Figure S6: Top 40 treatment-responsive taxa in the rhizosphere, per tree species, time point and fraction (DESeq2, padj < 0.05, $|\log_2 FC| > 0.5$).** Red = enriched, blue = depleted in treated plants. For display, one ASV per genus and condition (largest $|\log_2 FC|$) is shown; all significant ASVs are listed in **Table S3**.

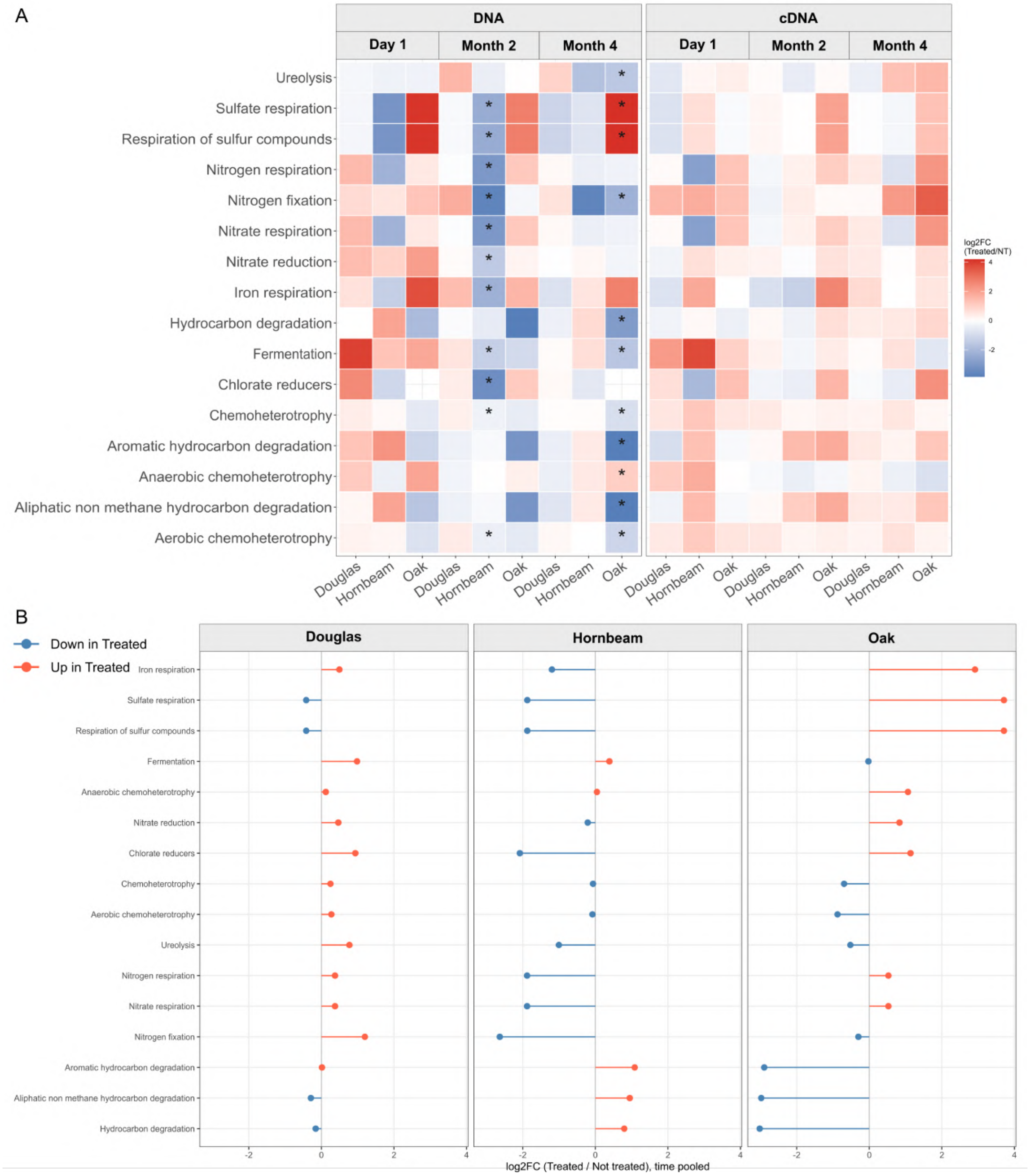


**Figure S7: Treatment-responsive FAPROTAX functions in the rhizosphere.** (**A**) $\log_2$FC (treated/untreated) of the 16 functions significant in at least one tree species × time point (Wilcoxon rank-sum test, BH $< 0.05$), for DNA and cDNA. Red = enriched, blue = depleted in treated plants. (**B**) Time-pooled $\log_2$FC of these functions in the DNA fraction, per tree species.

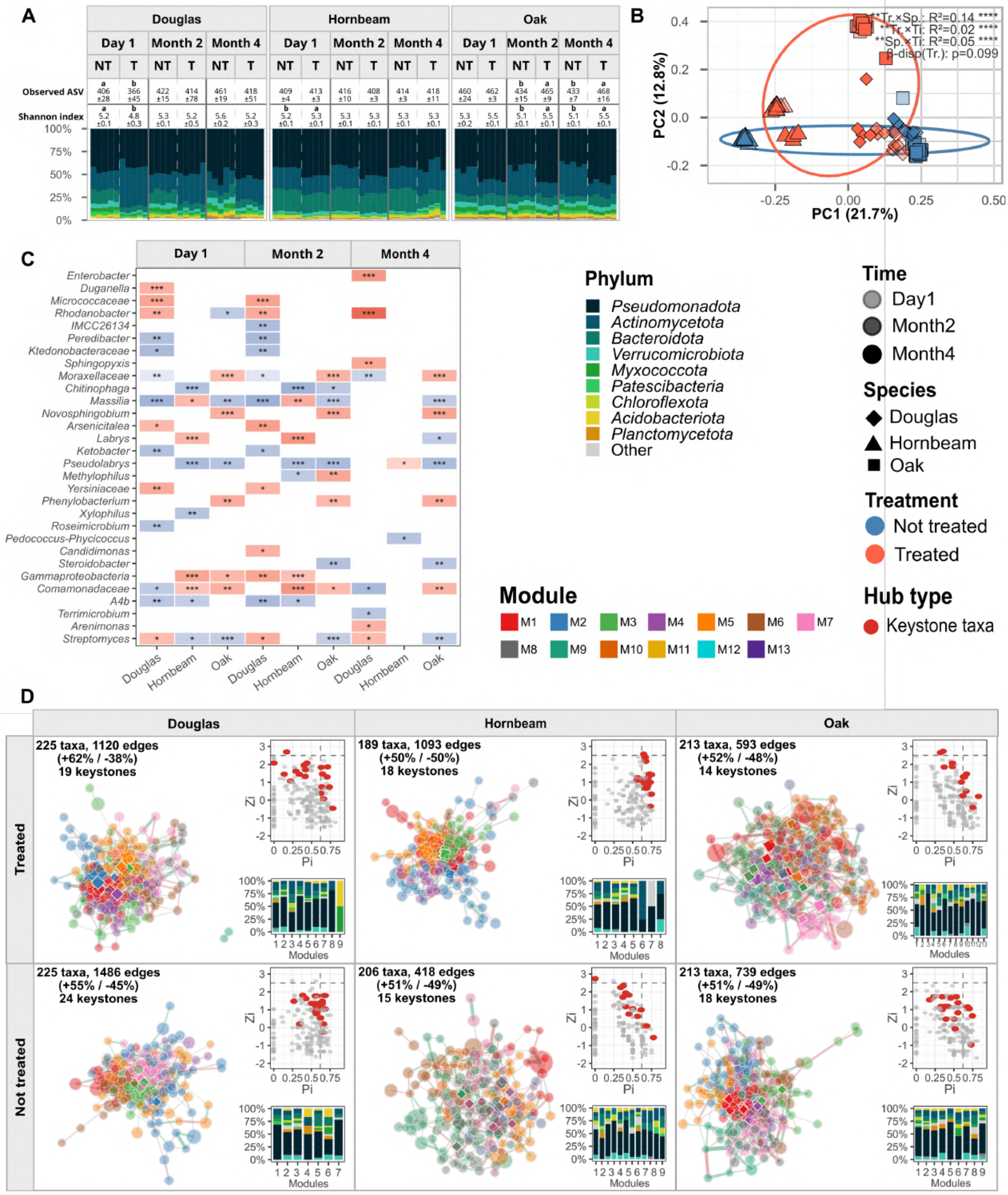


**Figure S8: Root bacterial communities.** (**A**) Phylum composition and Shannon diversity per tree species, time point and treatment; letters show pairwise Wilcoxon tests (BH within tree species). (**B**) PCoA of Bray-Curtis dissimilarities with PERMANOVA (999 permutations; Tr = treatment, Sp = tree species, Ti = time; * $p < 0.05$, ** $p < 0.01$, *** $p < 0.001$). (**C**) Genera differentially abundant between treated and untreated plants (DESeq2, padj < 0.05; $|\log_2 FC| > 1$). (**D**) Co-occurrence networks per tree species and treatment. Node colour = phylum, node size = degree, and diamonds mark keystone taxa.

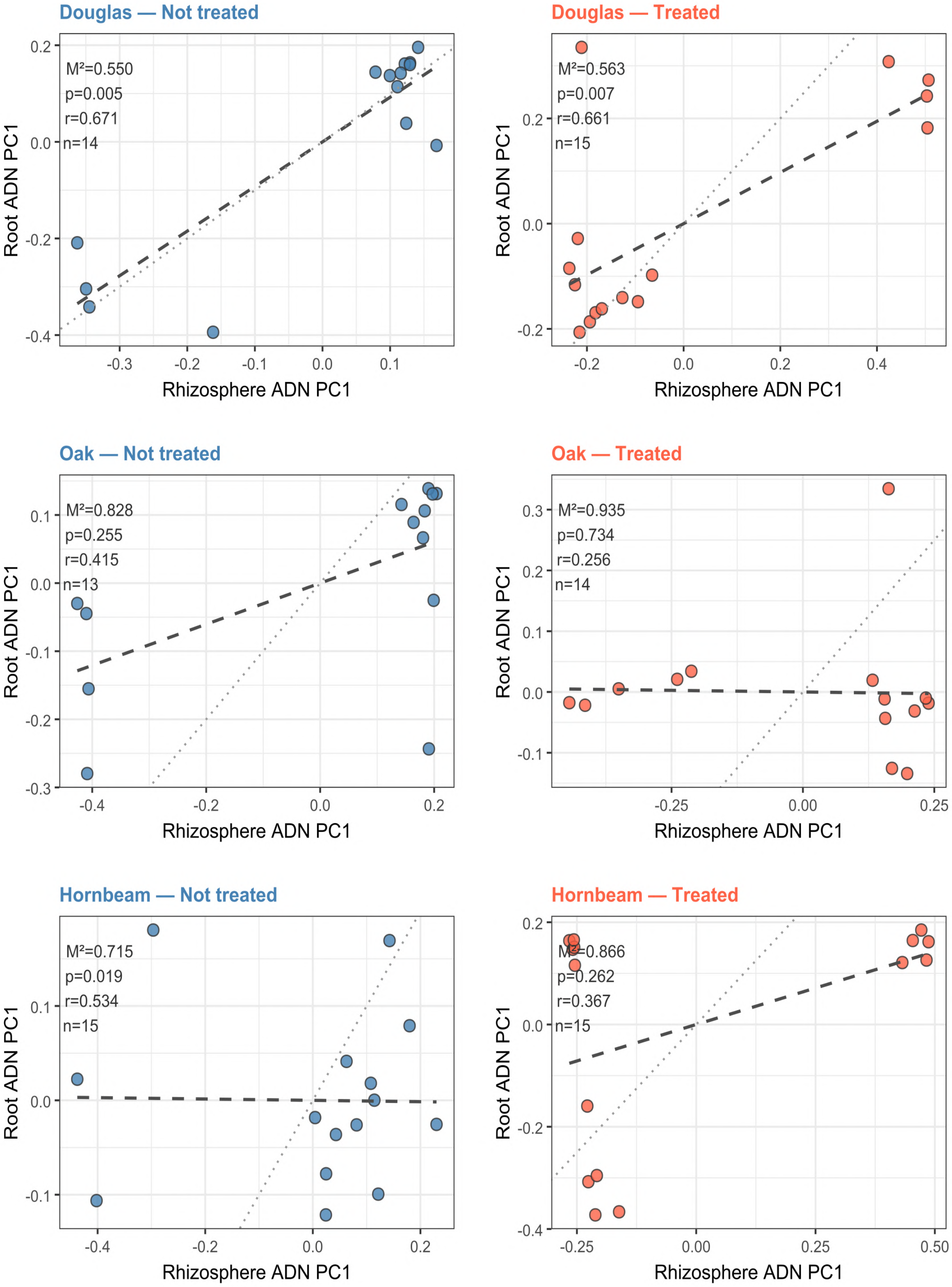


**Figure S9: Rhizosphere-root coupling of bacterial communities per tree species and treatment.** Each point is one plant, plotted by its PC1 score in the rhizosphere (x) and root (y) PCoA (DNA). Dashed line: linear fit; dotted line: 1:1 line. $M^2$, p and r from Procrustes analysis (999 permutations).

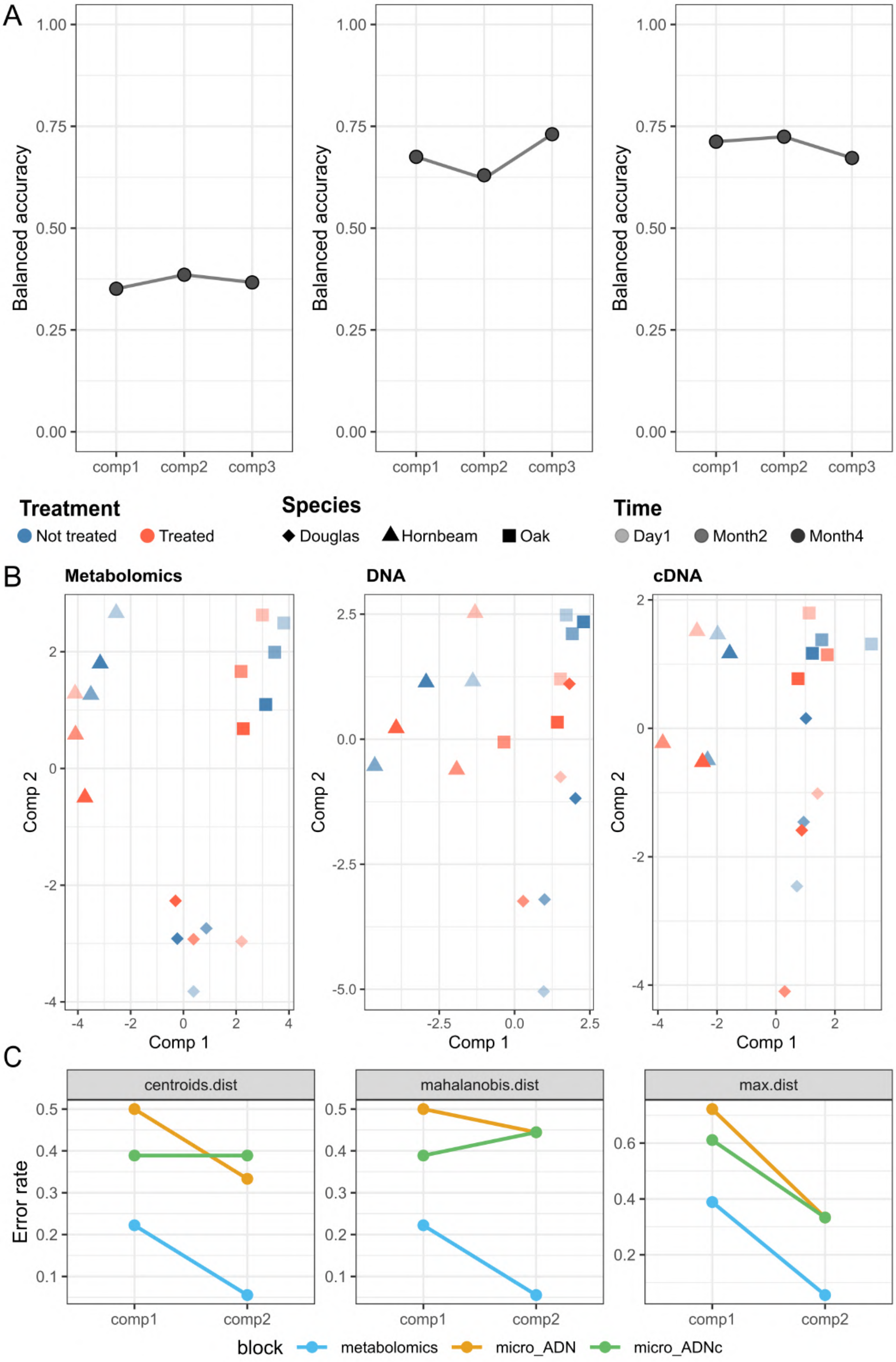



**Figure S10**: Cross-validation of the multivariate models. (**A**) PLS-DA balanced accuracy (treated vs untreated) per tree species and number of components, by repeated 3-fold cross-validation (50 repeats). (**B**) DIABLO sample scores (components 1 and 2) for the metabolite, DNA and cDNA blocks. (**C**) DIABLO leave-one-out error rate per block and component, for the centroid, Mahalanobis and maximum distances.

### Supplementary tables

**Supplementary Table 1**: **Physicochemical properties and GPS coordinates of the field soil used as substrate.** Values are means ± standard error (n = 3).

**Supplementary Table 2**: **Matching of inoculant candidate ASVs to RefSeq reference sequences of *Azotobacter chroococcum* and *Paenibacillus mucilaginosus*, with percent identity and SILVA taxonomy.**

**Supplementary Table 3**: **Differentially abundant ASVs in the rhizosphere and in unplanted bulk soils of treated versus untreated samples, per compartment, tree species, time point and fraction.** Enriched = higher in treated, depleted = higher in untreated (DESeq2, $padj < 0.05$, $|log2FC| > 0.5$). For bulk samples, time was included as a covariate.

**Supplementary Table 4**: **Co-occurrence network metrics per tree species and treatment for the DNA fraction, in the rhizosphere (including potting soil-grown hornbeam) and the roots**. Metrics are nodes, edges, density, modularity, number of keystone taxa, and the proportion of positive and negative edges (Spearman, $|r| > 0.6$, $p < 0.05$).

**Supplementary Table 5**: **FAPROTAX-inferred functions compared between treated and untreated rhizospheres, per tree species, time point and fraction.** $Log_2FC$ and BH-adjusted p-values (Wilcoxon rank-sum test) are given for every function tested.

**Supplementary Table 6**: **Differentially abundant ASVs in the roots of treated versus untreated seedlings, per tree species and time point.** Enriched = higher in treated, depleted = higher in untreated (DESeq2, padj $< 0.05$; $|\log_2 FC| > 1$).

**Supplementary Table 7**: **Priority root metabolites in soil-grown seedlings of the three tree species and in potting soil-grown hornbeam, with SIRIUS/CANOPUS annotation.** p_treatment and p_interaction (PLS-DA VIP $> 1$ and $p < 0.05$ for treatment or treatment × time) are raw p-values, and fdr_treatment and fdr_interaction are their BH-adjusted values.
